# PerturbNMF: Scalable inference, analysis, and annotation of gene programs from Perturb-seq experiments

**DOI:** 10.64898/2026.12.09.772704

**Authors:** Yanyan Alexandra Mo, Olga Pushkarev, Xiaochen Fan, Tri C. Nguyen, Revant Gupta, Tony Zeng, Philine Guckelberger, Helen Y. Kang, Adam Klie, Amanda Everitt, Shanshan He, Gavin R. Schnitzler, Christopher S. McGinnis, Dulguun Amgalan, Kayla Brand, Maya U. Sheth, Andreas R. Gschwind, Oriane Matthys Rubio, Kristy Red-Horse, Ansuman T. Satpathy, Hannah Carter, Samuel G. Rodriques, Rajat M. Gupta, Jesse M. Engreitz

## Abstract

Recent advances in CRISPR-based approaches such as Perturb-seq have made it possible to systematically perturb candidate disease genes and identify gene programs — transcriptional signatures downstream of perturbations that can help to reveal biological pathways, annotate understudied genes, and discover disease mechanisms. However, we still lack consistent and scalable computational approaches to infer gene programs, identify their regulators, and annotate their functions. To address these challenges, we present PerturbNMF, a scalable workflow to infer, evaluate, and interpret gene programs from Perturb-seq data. To infer gene programs, PerturbNMF takes Perturb-seq expression data as input and applies GPU-accelerated consensus non-negative matrix factorization (cNMF). To evaluate gene programs, PerturbNMF assesses both statistical and biological coherence to select hyperparameters and implements a suite of rigorous statistical tests to identify perturbed genes that regulate each program. To interpret gene programs, PerturbNMF implements enrichment tests and agentic AI tools to map program genes and their regulators onto known biological pathways and prioritize novel findings. Using PerturbNMF, we reproduced the original findings from a coronary artery disease dataset in days rather than months and, together with an AI co-scientist, prioritized NFIB as a novel candidate regulator of extracellular matrix genes in endothelial cells. PerturbNMF is already in use in the Impact of Genomic Variation on Function (IGVF) and Molecular Phenotypes of Null Alleles in Cells (MorPhiC) consortia, where it pairs scalable computational inference with domain knowledge to accelerate biological discovery from Perturb-seq data.

## Main

A fundamental goal in genomics is to understand how genes function together in biological pathways to influence cellular phenotypes and disease^1,2^. A powerful way to study these relationships is to use Perturb-seq^3–7^, which pairs CRISPR with single-cell RNA-seq, to measure transcriptional effects of perturbing genes genome-wide. Matrix factorization methods can then be applied to these data to identify “gene programs” representing sets of genes that are co-expressed across single cells or that respond synchronously to perturbations^8–13^. Because many genes can be implicated in the same biological process, the main challenge is to identify where they converge. Programs address this by grouping co-regulated genes into biologically coherent sets, and connecting perturbed upstream genes (regulators) to the downstream genes whose expression they control. Previous studies have demonstrated the utility of this approach for revealing new molecular functions of understudied genes^14–18^, learning gene pathways and complexes by grouping perturbations with similar phenotypes^14,15,19,20^, identifying signaling pathways that modulate cell differentiation or stimulus response^19–23^, and identifying convergence of disease risk variants onto biological pathways^12,24–26^. Technological advances in the scalability of CRISPR-based approaches now allow profiling of millions of cells and hundreds to thousands of perturbations at a time, making Perturb-seq a key assay for major NIH-funded projects, including the IGVF Consortium^1,27^, MorPhiC Consortium^2^, and Bridge2AI program^28^.

Yet it remains challenging to learn gene programs and to interpret them in the context of the biological system or question of interest. First, perturbation datasets have scaled from thousands to millions of single cells^14,20,29–31^, making computational efficiency a major bottleneck. Second, Perturb-seq experiments vary in their design, assays, and covariates, creating a large parameter space to consider for gene program analysis^32^. Third, interpretation of gene programs is difficult due to factors such as cell state heterogeneity at the start of the experiment, technical artifacts related to cell quality or batch effects, and cell state-specific responses to perturbations^33,34^. These challenges are particularly pressing for large scale consortium efforts, where gene programs must be inferred, annotated and interpreted consistently across varying perturbation designs and biological contexts.

PerturbNMF addresses these challenges in a single workflow. It learns gene programs from the Perturb-seq data in an unsupervised, data-driven fashion and identifies perturbations that affect each program. The workflow then deploys AI agents to propose biological functions for each program based on domain-specific literature and curated databases, and to propose novel data-driven hypotheses for experimental follow-up. Developed as an analysis pipeline in the IGVF^1^ and MorPhiC Consortia^2^, PerturbNMF has been applied to analyze Perturb-seq experiments with diverse goals and experimental designs^19,23,24^. Here, we describe the key capabilities of PerturbNMF and demonstrate its utility in discovering novel regulators of endothelial cell biology.

PerturbNMF has three major steps (**Fig. 1**):

**Figure 1.**
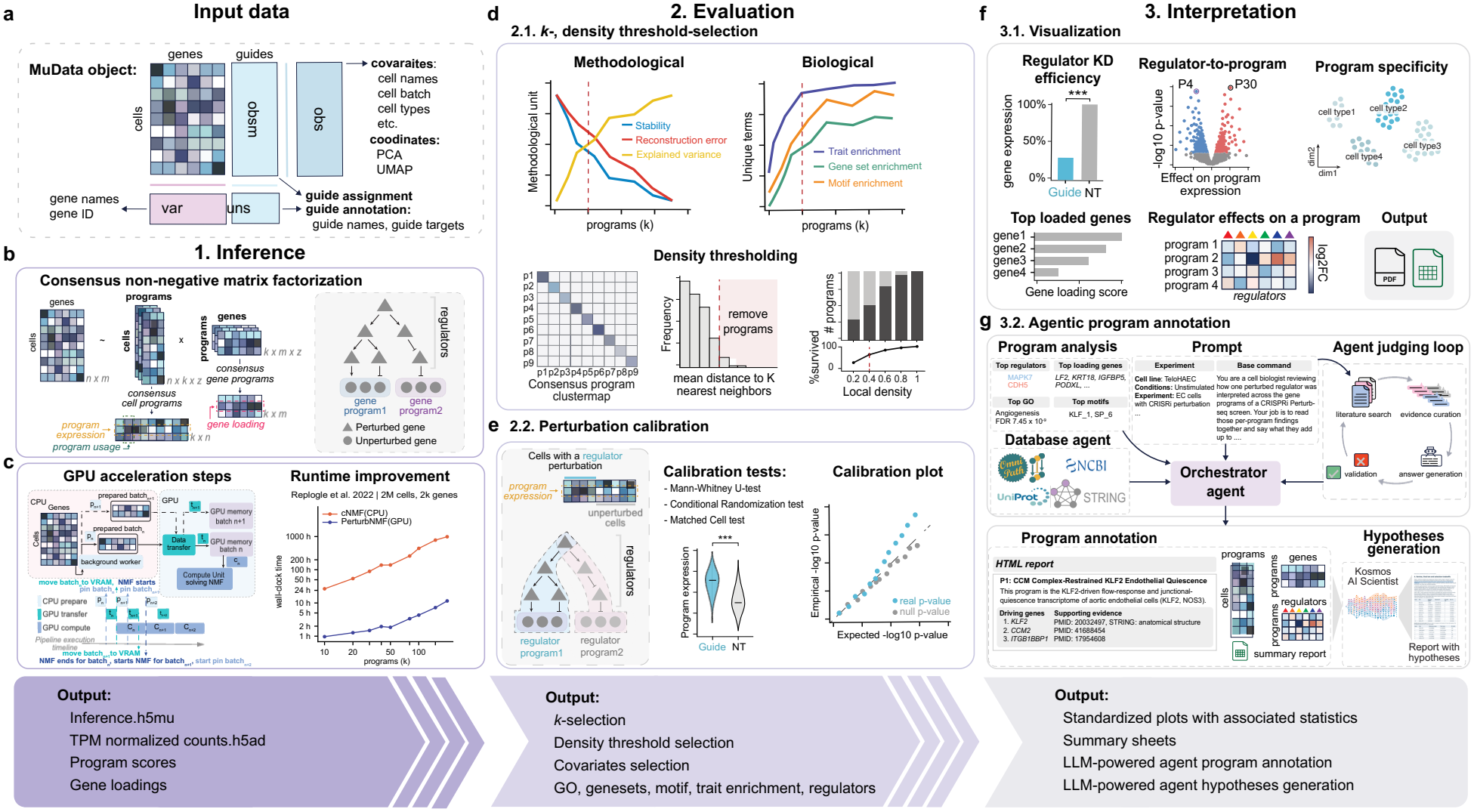
PerturbNMF provides a scalable framework for gene program discovery and analysis. **a.** Input for PerturbNMF represents a standardized MuData object containing scRNA-seq count and guide assignment matrices, alongside metadata with covariates, gene and guide annotations. **b.** Inference step of PerturbNMF decomposes the count matrix (*n* cells, *m* genes) into two latent representations via cNMF: a cellular usage matrix, describing the activity of each program across cells, and a gene program matrix, describing groups of co-regulated genes. The procedure is repeated *z* times to create consensus gene matrix by taking the median across genes. The consensus cell by program matrix is obtained by refitting the consensus gene matrix against the expression matrix. **c.** GPU acceleration is enabled via multithreading: a CPU worker alternately fills two pinned-memory buffers, while the GPU copy engine transfers batches to VRAM for NMF computation on the GPU’s compute units. At 200 components, run time is reduced 87-fold on a Perturb-seq dataset of two million cells and two thousand genes. **d.** Evaluation block allows users to select *k* based on a range of statistical and biological metrics. Programs are then filtered by adjusting the density threshold. **e.** For the selected *k* and user-defined set of covariates, PerturbNMF performs perturbation association and calibration testing with the Mann-Whitney U test, Conditional Randomization test (CRT), or matched cell program differential expression test (matched programDE). **f.** Interpretation steps provide a robust and reproducible way to identify and annotate programs. The pipeline automatically summarizes inferred programs statistics in user-friendly summary sheets and plots in HTML or PDF reports. **g.** The agentic component of the Interpretation step extends the descriptive analyses of the Evaluation stage by integrating public databases (e.g., Omnipath, STRING and Uniprot) with prior knowledge curated from the literature. Hypothesis generation is performed by Kosmos from Future House.

### 1. Inference

To learn gene programs, PerturbNMF implements GPU-accelerated cNMF by decomposing the expression matrix (**Fig. 1a**) into cell usage and gene program matrices defined by *k* latent factors (programs), repeating the non-deterministic NMF procedure *z* times and consensus clustering the estimated factors to improve stability (**Fig. 1b**). This provides a denoised latent space representation of cell identity, where each cell is represented by a vector of length *k* (program usage) showing how much each program contributes to that cell. Each program is represented by a vector of length *m* (number of genes) showing each gene’s contribution to the program (gene loading). Throughout the manuscript, we use “gene program” for genes that vary together across cells and “program usage” for the contribution of that program to a cell’s expression profile.

To make cNMF practical for datasets containing hundreds of thousands to millions of cells, PerturbNMF implements a GPU-accelerated cNMF framework in PyTorch (torch-cNMF), using the hierarchical alternating least square algorithm (HALS^35^) and a custom data-loading pipeline to optimize memory usage (**Fig. 1c, Methods**). This GPU implementation is substantially faster than the CPU-based scikit-learn implementation^36^. For example, to learn gene programs from a two million-cell Perturb-seq dataset using 2,000 highly variable genes (HVGs) and 200 components^14^, PerturbNMF’s GPU-accelerated cNMF required 11.52 hours, versus 987.9 hours for CPU-based cNMF (**Fig. 1c**, **Table 1**). This memory and computational optimization allows PerturbNMF to operate on all expressed genes, instead of a subset of HVGs, in each Perturb-seq experiment, improving biological enrichments (71.4% more GO terms, 112.8% more genesets, 49.5% more regulators, 47.6% more motifs for promoters and 273% more for enhancers; **Fig. S1a**) and program recovery (with 2000 HVGs, 7% are recovered; with 5,000 HVGs, 23% are recovered and with 8,000 HVGs, 60% are recovered out of all 60 programs, **Fig. S1b-d, Table 1**), as restricting factor analysis to HVGs can miss genes that respond to only one or a small number of perturbations.

### 2. Evaluation

cNMF requires specifying *k*, the number of latent factors (programs), and provides diagnostics for reconstruction error and program stability to guide *k*-selection^8^. However, a statistically stable decomposition does not necessarily correspond to the resolution at which biologically meaningful programs are best recovered. To help select an appropriate *k*, PerturbNMF evaluates biological coherence and saturation across a range of *k* (**Fig. 1d, Methods**)^12^. Specifically, PerturbNMF charts how the number of unique enriched gene sets, transcription factor motifs, and perturbations with significant effects change as a function of *k*, and provides summary plots alongside recommended *k* value (**Fig. S2a-c**).

To assess associations between upstream perturbations and downstream gene program responses across experimental designs and biological systems, PerturbNMF implements three statistical tests (**Fig. 1e**):

i. a nonparametric Mann-Whitney U-test for low multiplicity of infection (MOI) experiments, which compares program usage between cells carrying a given perturbation and cells carrying negative-control gRNAs. For example, we applied this approach to a Perturb-seq dataset in telomerase-immortalized human aortic endothelial cells (TeloHAEC) generated at a low MOI of 0.2^15^ (**Methods**);
ii. a conditional randomization test (CRT), which estimates perturbation effects on normalized program usage using covariate-adjusted regression and assesses significance against a null distribution generated by resampling perturbation assignments from a fitted covariate-conditioned propensity mode. For example, we previously applied this approach to Perturb-seq data during differentiation of induced pluripotent stem cells (iPSCs) into endothelial cells at high MOI of 5-6^37^ (**Fig. S2d**, **Methods**);

and (iii) a matched-cell program differential expression test (“matched programDE”), which matches perturbed cells to controls with similar propensity scores and estimates effects on log-transformed program usage using covariate-adjusted regression. Matched programDE calculates p-values by comparing regression coefficients, standardized by cluster-robust standard errors with a reference t-distribution (**Methods**).

These tests offer complementary strengths and limitations. The Mann-Whitney U-test provides a simple rank-based comparison without assuming a specific outcome distribution, but it does not adjust for covariates. CRT constructs a null distribution through conditional resampling, reducing reliance on a theoretical reference distribution for the regression statistic, but is computationally intensive and depends on accurate modeling of perturbation assignment. Matched programDE is generally faster because it avoids repeated null resampling but calculates p-values by approximating the null distribution of the standardized regression coefficient with a t-distribution. While this process provides additional standard error estimation that can help with downstream analyses, comparison across conditions, and confidence intervals, its approximation can be inaccurate when program activity is supported by few cells or few independent matched sets. PerturbNMF reports calibration results for each test to guide method selection for individual datasets (**Fig. S2d;** e.g., CRT outputs in **Table S2**).

### 3. Interpretation

PerturbNMF generates standardized reports summarizing gene programs, regulators, and their relationships, as well as key metrics related to quality control of the Perturb-seq experiment and cNMF fit (**Fig. 1f**).

Gene program analysis generates large volumes of data with multiple statistical associations between perturbations, programs, and genes. Interpreting the biology behind these associations is challenging and time consuming, requiring experts to do careful literature research, propose program labels and mechanistic hypotheses in a studied system. To determine which associations are consistent with established biology and which point to new hypotheses, PerturbNMF uses agentic AI workflows that annotate gene programs and their regulators and propose novel hypotheses for expert review (**Fig. 1g, Methods**). For each gene program, the annotation agent reviews published literature about program genes, generates a program label (*e.g.*, “Biogenesis of ribosomes”), identifies marker genes that support the label, and cites references^38–40^ (Methods). It also considers information about the cellular context of the experiment, reviews results of deterministic enrichment tests, and detects and flags technical factors, such as gene programs that correspond to poor cell quality or batch effects (**Methods**). Next, a second agentic workflow, Kosmos^41^, reviews gene program annotations, regulators, and other PerturbNMF outputs to propose testable molecular and cellular hypotheses (*e.g.*, “The screen associates CHD4 targeting with increased program usage. The hypothesis is that CHD4 restrains a persistent endothelial contractile RNA state, either within the cell or through its control of extracellular proteolysis.”). This step iterates through hypothesis generation, deep research, and synthesis (**Methods**). Each proposed annotation and hypothesis provides links to the supporting evidence, including program genes, perturbation effects, enrichment results, and literature evidence, allowing users to independently evaluate the underlying rationale.

PerturbNMF is an open-source software package available at https://github.com/EngreitzLab/PerturbNMF/. The companion website provides comprehensive documentation and tutorials for general use at https://engreitzlab.github.io/PerturbNMF/. Three case studies demonstrate how to apply PerturbNMF across cell lines and experimental designs, including time-course experiments, disease-focused studies, and genome-wide screens. These case studies are available at https://ymo6.github.io/program-reports.

#### Application

To benchmark PerturbNMF and illustrate how it can learn and annotate gene programs, we re-analyzed a Perturb-seq dataset we previously generated to understand the contributions of endothelial cells to coronary artery disease (CAD)^12^. In that study, CRISPR interference (CRISPRi) was applied in TeloHAEC to knock down genes in CAD-associated loci. We found that CAD GWAS loci converged on a set of gene programs regulated by the cerebral cavernous malformations (CCM) pathway, including *TLNRD1* and *CCM2*.

To evaluate gene program inference, we applied PerturbNMF to the final quality-controlled expression matrix (214,449 single-guide cells; 17,472 expressed genes), with 60 programs and 100 iterations, consistent with the previous study. PerturbNMF (“GPU, 2026” in **Fig. 2**) identified programs that were highly similar both to those from the CPU implementation (“CPU, 2026”) and to those from the original study (“CPU, 2024”; **Fig. 2a**, **Fig. S3a,b; Methods; Table S3**). GPU implementation showed 32-fold faster run-time as compared to CPU implementations (**Fig. S3c**), comparable statistical and biological fits (**Fig. 2b**, **Fig. S3d**), and a similar number of significantly enriched Gene Ontology (GO) terms, gene sets, and regulators (**Fig. 2b, Fig. S3e; Table S4,5**). Remaining differences in program loadings were consistent with changes in the random seed, rather than due to the GPU versus CPU implementations (**Fig. S3f**).

**Figure 2.**
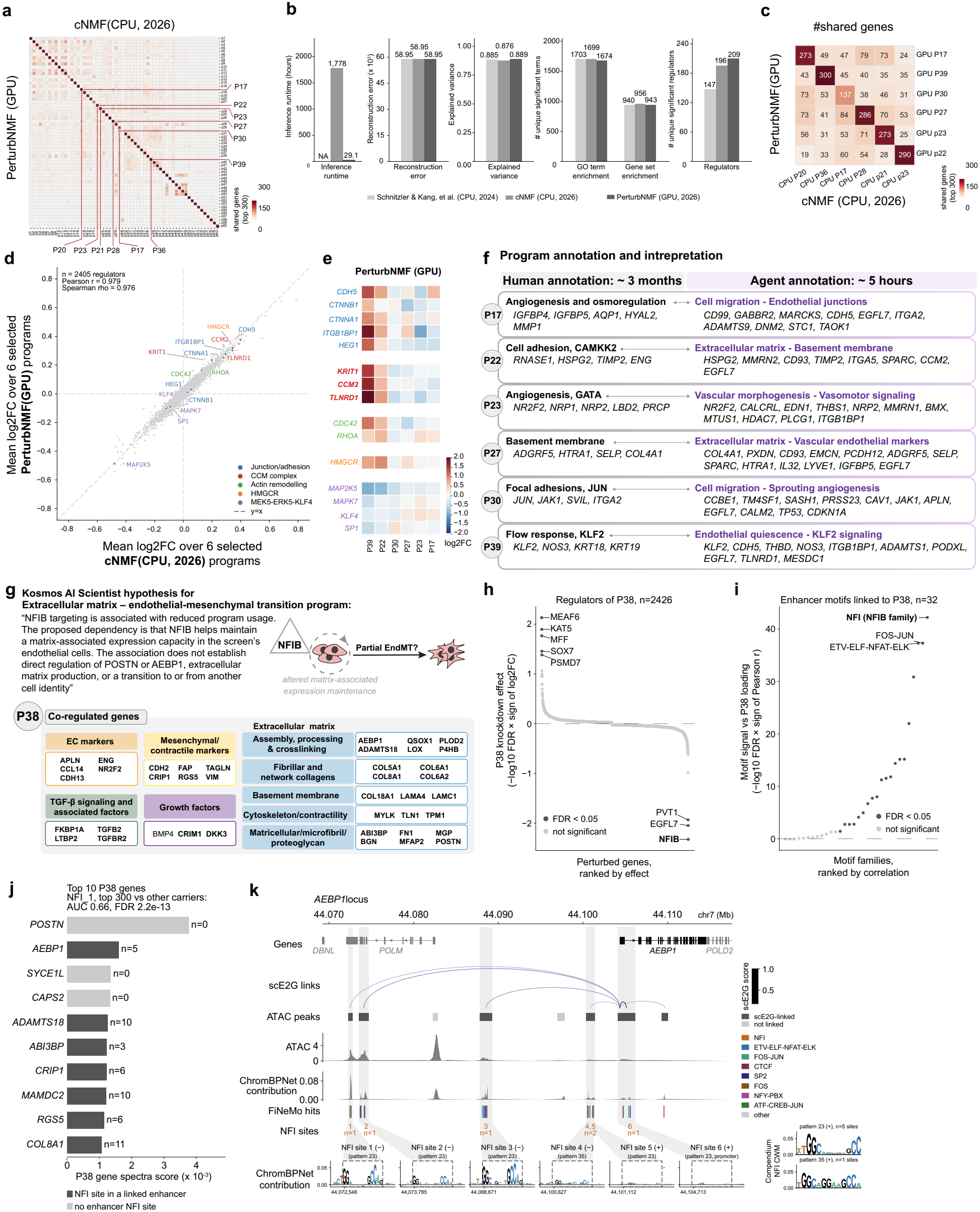
PerturbNMF accelerates program discovery, and recovers convergence on the CCM pathway. **a.** Clustermap of the top 300 genes shared between PerturbNMF (GPU, 2026) and cNMF (CPU, 2026) programs, highlighting six programs enriched for CAD variants. **b.** Comparison of statistical and biological evaluations of programs identified by Schnitzler & Kang et al. (2024), PerturbNMF (GPU, 2026) and cNMF (CPU, 2026). **c.** Clustermap of the top 300 genes for the six selected CAD-associated programs: P17, P39, P30, P27, P23, and P22 identified by PerturbNMF, corresponding to P20, P36, P17, P28, P21, and P23 identified by cNMF, respectively. **d.** Log2 fold changes (log2FC) of key CAD-associated genes in the six selected CAD programs, shown for the cNMF (CPU, 2026) run versus PerturbNMF (GPU, 2026) run. **e.** Clustermap of Pearson correlation coefficient (r) and Spearman correlation coefficient (ρ) across 2,405 perturbations for PerturbNMF (GPU, 2026) and cNMF (CPU, 2026) programs, highlighting CAD-associated regulators. **f.** Comparison of agentic program annotation of previously discovered CAD programs in Schnitzler & Kang et al. (2024) and matched PerturbNMF (GPU, 2026) programs. **g.** Mechanistic hypothesis prioritized by Kosmos for P38 “Extracellular matrix – endothelial-mesenchymal transition program”. **h.** Ranking of 2,426 perturbed genes by their knockdown effect on P38 (signed -log10 FDR), with NFIB being the strongest negative regulator. **i.** Ranking of 32 transcription factor (TF) motif families by the correlation between their Fi-NeMo motif signal in scE2G enhancers and P38 gene loadings (signed -log10 FDR of Pearson r). **j.** Top 10 P38 genes ranked by spectra score, highlighting genes with NFI motif family TF binding sites (TFBS) in scE2G enhancers (*n* shows the number NFI motif hits found in scE2G enhancers). AUC and FDR correspond to the enrichment of NFI motif scores in the top 300 P38 genes compared with other genes carrying NFI TFBS (one-sided Mann-Whitney U test). **k.** Locus plot of *AEBP1*, the highest scoring P38 gene with NFI sites in scE2G enhancers. The tracks from top to bottom show: genes; scE2G links colored by scE2G score; ATAC peaks; normalized ATAC signal; ChromBPNet contribution scores; TF motif hits identified with Fi-NeMo based on the MotifCompendium database; NFI family TFBSs; zoom-in ChromBPNet contribution scores, and underlying contribution weight matrices (CWMs) for the NFI motif patterns.

PerturbNMF also accurately recovered the regulators reported in the original study (**Fig. S4a,b**). For example, we compared the effects of all perturbed genes with more than 10 cells (n=2,405) on 6 programs previously annotated as downstream of the CCM complex, and observed a very high correlation between programs mapped with PerturbNMF (GPU, 2026) and the original study (Pearson’s r = 0.956; **Fig. 2c,d, Methods**). For each of the six CAD programs, we compared the top 10 genes and top 10 GO terms between the two implementations. Across the six programs, the implementations shared 88.5% top-ranked genes and 80.4% top-ranked GO terms (**Fig. S5a-f, Table S3**). The core logic of the CCM pathway was cleanly preserved (**Fig. 2e, Fig. S6a**). In the six CAD programs (P17, P22, P23, P27, P30 and P39), PerturbNMF (GPU, 2026) recovered 91% of the unique regulators (Mann-Whitney U test) originally associated with these programs and 79% more unique regulators compared to the previous published analysis (**Fig. S6b**).

To annotate the biological relationships among genes in each program, we applied the agentic annotation workflow (**Methods**) and identified programs related to a wide array of cellular functions, including cell cycle programs (*e.g.*, P28: cell cycle – chromosome segregation: *BIRC5, CENPW, CDKN3*), inducible stress responses (*e.g.,* P19: oxidative stress response – NRF2 ARE targets: *BACH1, NQO1, TXNRD1*), and endothelial cell-specific programs (*e.g.*, P23 vascular morphogenesis – vasomotor signaling: *NR2F2, CALCRL, EDN1*), as we observed previously^12^ (**Fig. 2f**). When applied to the 60 programs described in the original study, the agentic workflow indeed closely matched the labels that we previously manually annotated (**Table S6, Methods**). In some cases, the agentic workflow proposed labels that, upon closer inspection, were more specific and accurate than the original labels (**Table S6**). Importantly, the AI workflow required an estimated 5 total hours vs an estimated 3 months for our previous manual annotation process, with a cost of $2 per program for API usage.

To nominate novel biological relationships identified with PerturbNMF and accelerate discovery, we applied Kosmos, a data-driven AI scientist from FutureHouse^41^. We asked Kosmos to prioritize ten hypotheses with a proposed mechanism linking the regulator to the program’s genes in the context of endothelial cell biology and not previously explored (**Methods**). One hypothesis that emerged involved *NFIB*, a transcription factor (TF) whose knockdown led to down-regulation of P38 (“Extracellular matrix – endothelial-mesenchymal transition program”, log2FC=-0.69, *q* = 0.0047; **Fig. 2g,h**). Kosmos’s hypothesis for P38 stated “*The proposed dependency is that NFIB helps maintain a matrix-associated expression capacity in the screen’s endothelial cells. The association does not establish direct regulation of POSTN or AEBP1, extracellular matrix production, or a transition to or from another cell identity*.”. Program 38 is dominated by extracellular matrix (ECM) genes (e.g., *POSTN, AEBP1, ABI3BP, COL8A1, MGP, BGN*), endothelial cell markers (e.g., *APLN, CDH13, ENG*), mesenchymal markers (e.g., *CDH2, VIM, TAGLN, FAP*), TGF-beta pathway members and associated regulators (*TGFB2, TGFBR2, LTBP2*), and fibrillar and network-forming collagens (*COL5A1, COL6A1*). This program lacks TFs classically linked to full endothelial to mesenchymal transition (EndMT), such as SNAI1/2, TWIST1, ZEB2, suggesting that this program represents a matrix-producing endothelial state with features of partial EndMT^42,43^(**Fig. 2h; Table S7**). Previous studies have shown that NFIB regulates the key EC marker gene Von Willebrand Factor^44,45^; that NFI binding sites mediate TGF-beta activation of type I collagen transcription^46^; and that NFIB regulates *epithelial*-to-mesenchymal transition in other contexts, such as in small cell lung cancer and melanoma^47–49^. However, a regulatory role of NFIB in endothelial matrix programs or partial EndMT has not been demonstrated. Given the important role of these processes in CAD, pulmonary hypertension, and other vascular diseases^50,51^, we further investigated the hypothesis that NFIB regulates gene expression characteristic of partial EndMT.

To test whether the regulatory relationship between NFIB and P38 could be direct, we looked for enrichment of NFI family motifs in enhancers linked to P38 genes. We collected 10x Multiome data from unperturbed TeloHAECs (**Methods**), applied ChromBPNet^52^, TF-MoDISco^53^ and Fi-NeMo^54^ to identify TF motif instances in accessible regions (**Fig. S7a-f**), and used scE2G^55^ to link regulatory elements to their target genes (**Methods**). The NFI motif family had the strongest correlation with P38 gene loadings (**Fig. 2i**), with NFI motifs found in scE2G enhancers of 204 of the top 300 P38 genes (*e.g.*, **Fig. 2j; Table S8**). Among genes carrying NFI sites, those in the top 300 had stronger NFI sites than other genes (AUC=0.66, FDR=2.2 x 10^-13^; **Table S8**, **Methods**). For example, NFI sites were found in enhancers of extracellular matrix genes *AEBP1* (**Fig. 2k**), *ADAMTS18* (**Fig. S7g**), and *ABI3BP* (**Fig. S7h**). Together, our analyses nominate NFIB as a candidate direct transcriptional activator of a set of ECM and EndMT-like genes in endothelial cells. The convergence of perturbation-derived program associations, TF motif enrichment, and scE2G predictions provides complementary evidence supporting this regulatory hypothesis, although direct NFIB binding and transcriptional activation remain to be experimentally established.

## Discussion

Perturb-seq is now being applied at scale across many cell types and biological contexts, and together with computational toolkits for program discovery and interpretation, can enable discovering genes and pathways that underlie disease^12,19,20,25^. Gene programs provide an organizing framework by grouping co-varying genes to perturbations and organizing regulators into pathways^8^. Such programs enable identification of convergence of genetic variants onto particular biological pathways and novel mechanisms of disease risk^12,18,19,23,26^. However, it has been difficult to infer and annotate programs, identify regulators with appropriate statistical calibration across experimental designs, interpret the complex relationships among genes, and achieve the scale and consistency needed to support large-scale data production efforts.

PerturbNMF addresses each of these challenges in a single pipeline and fills a critical gap in existing methodologies. Compared with other tools for integrative single-cell perturbation analysis^56^, PerturbNMF unifies gene program inference, evaluation, perturbation to program association testing, and annotation of programs using agentic tools. First, by moving cNMF from CPU to GPU, PerturbNMF enables the analysis of contemporary datasets containing millions of cells and thousands of perturbations. Second, covariate-aware statistical testing of perturbation effects on program usage allows connecting upstream regulators to the programs they control across complex cell type compositions and designs, allowing regulators and their effects to be prioritized quantitatively. Third, PerturbNMF accelerates program annotation and interpretation. The complex and tedious process of interpreting the biological significance of each program is simplified by combining agentic AI tools, grounded in thorough research of the scientific literature and curated databases, with the data and statistical associations defined by PerturbNMF. Together, these steps support harmonized, reproducible analyses across studies, cell types, and experimental designs, and take users from Perturb-seq data to program mapping to biological interpretation.

Interpreting and annotating the biological significance of gene programs has been particularly challenging, similar to the problem of understanding a set of differentially expressed genes or a set of hits from a genetic screen. Ultimately, we infer the meaning of such gene sets from their relationships within the experiment, and their relationships with prior knowledge. Manual program label curation has previously required months of searching relevant literature for gene names in the cellular context of interest, cross-referencing program genes with external datasets and databases, and interpreting the results. This process can be dramatically accelerated by agents. In our analyses, the agentic AI workflow demonstrated a scalable strategy to annotate gene programs. Agent-based program labels matched those from human experts, occasionally highlighted biological or technical findings missed in our previous curation, and were produced in a much shorter timeframe. In prioritizing hypotheses, the AI scientist sifted through many candidate genes and pathways, screened hypotheses against existing literature, and accelerated the identification of new genes linked to disease-relevant processes. Human review nonetheless remains essential to ensure the accuracy of the annotations and the relevance of the selected literature. PerturbNMF’s modular design will allow incorporating improving agentic capabilities and updated databases in the future.

PerturbNMF will accelerate biological discovery across diverse systems. Here, we explore genetic regulation in endothelial cells and nominate a role for *NFIB* in regulating an extracellular matrix program. In parallel studies, we have applied PerturbNMF to infer gene programs across cellular differentiation *in vitro* and in complex tissues *in vivo* – revealing a role for the Hippo mechanosignaling pathway in specification of vascular lateral mesoderm^23^, illuminating the molecular networks connecting congenital heart disease genes in valvular interstitial cells^24^, discovering negative regulators of collateral artery formation in intact murine brains^19^, and identifying causal gene programs in endothelial cells and smooth muscle cells that influence risk for coronary artery disease^57^.

Our study has limitations that highlight opportunities for future development. Gene programs inferred with cNMF appear to work well for identifying genetic convergence on biological pathways and defining relationships among regulators, but may not be the optimal framework for all analyses. While NMF programs capture large-scale transcriptional changes, other approaches may be more appropriate for finding non-linear interactions or perturbation responses^58,59^, smaller modules of highly co-expressed genes^60,61^, or inferring causality^62^. In PerturbNMF, we deliberately separate program inference from biological annotation to enable unbiased discovery from large-scale perturbation studies, but approaches that incorporate biological knowledge as priors^63^ may be more appropriate for applications with more complete references.

In summary, PerturbNMF provides an approach to infer, evaluate, and annotate gene programs. Our tool learns gene programs deterministically and passes the results to agentic tools that annotate programs and explore biological hypotheses. This framework enables harmonized analysis of gene programs across cell types and diseases. Continued efforts to build an atlas of gene programs will provide a foundation for understanding the biology of health and disease, annotating the functions of understudied genes, and interpreting the functions of genetic variants.

## Methods

### PerturbNMF Implementation details

We implemented the PerturbNMF cNMF analysis pipeline with three parts.

#### 1. Inference

Gene programs were identified using a GPU-accelerated cNMF pipeline (https://github.com/ymo6/torch_based_cNMF), which we adapted from the CPU implementation originally described by Kotliar et al., 2019^8^.

### 1.1. Problem formulation with CPU NMF

NMF is a non-convex optimization problem, and slight perturbation with initialization or solving algorithms could converge to different local optima. cNMF therefore runs many NMF with different initializations to infer robust gene programs using the median across matched componenets from multiple runs. To solve NMF problem, the solver takes a non-negative gene-by-cell count matrix *X* ∈ *R^ix^*^j^, then seeks to decompose into non-negative *W* ∈ *R^i✕k^* and *H* ∈ *R^k✕^*^j^ matrices representing program usage and gene program matrices, by minimizing the reconstruction error calculated by Frobenius norm

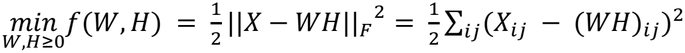

sk-cNMF solves this objective using scikit-learn’s *non_negative_factorization* routine with a coordinate descent (CD) solver. CD updates the parameters on H and W one element at a time according to

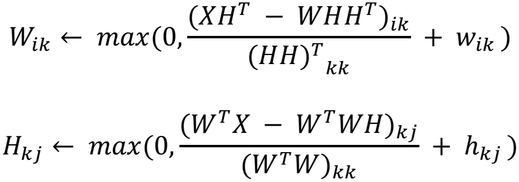

The CD solver updates individual parameters sequentially, using the most recently updated values when computing subsequent coordinate updates. These dependencies between program coordinates limit parallel execution within each cell’s usage vector or gene’s weight vector.

### 1.2 Inference of PerturbNMF with HALS solver

Rather than relying on the CD algorithm used in the original software, our implementation employs a hierarchical alternating least squares (HALS) algorithm to enable efficient, parallelized NMF factorization on GPU hardware. We adapted the GPU-accelerated https://github.com/lilab-bcb/nmf-torch library with customized memory handling to accommodate large single-cell datasets (https://github.com/ymo6/nmf-torch).

2 updates one program vector at a time while holding the remaining parameters fixed. For a gene-by-cell matrix *X* ∼ *WH* every update adjusts either a column of (W), containing one program’s weights across all genes, or a row of (H), containing one program’s activities across all cells. Updates within each vector can be computed in parallel on the GPU, while updates across programs remain sequential. The update rules are:

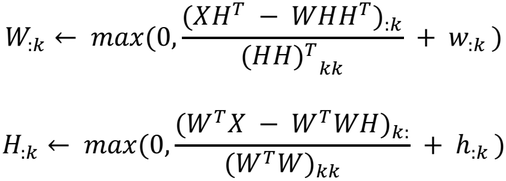

Both methods minimize the squared Frobenius reconstruction loss,

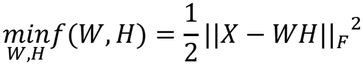

The vectorized HALS formulation is well suited to GPU computation but differs from the original CD implementation in its update structure and convergence monitoring. Scikit-learn’s CD solver assesses convergence using projected-gradient violations of the Karush-Kuhn-Tucker (KKT) conditions. Our HALS implementation instead monitors the Frobenius loss changes between updates and converges when the difference is smaller than a predefined tolerance.

This criterion integrates directly with the vectorized updates and measures stabilization of the factors rather than KKT stationarity. Although the projected-gradient criterion can also be parallelized, our implementation uses relative parameter changes because they can be monitored directly during the HALS updates without a separate projected-gradient evaluation. Empirically, tightening the tolerance and increasing the maximum iteration count allows our HALS solver to achieve evaluation metrics comparable to those of CD.

### 1.3 Multi-threading minibatch for NMF

GPU device memory is limited and smaller than host RAM, making full-batch NMF impractical for large single-cell datasets. We therefore implemented minibatch HALS, keeping the input matrix in host memory and transferring batches of cells to the GPU. Each batch update uses the corresponding cell-usage submatrix and the complete gene-program matrix.

To incorporate information from all cells when updating the gene programs, we maintain global sufficient statistics. For *n* cells in one batch:

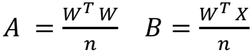

For each batch *b*, before updating a batch’s program usages, we subtract its previous contributions from these statistics:

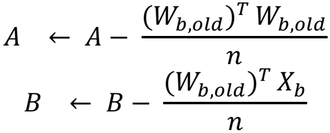

Then updates its program usage, sequentially over programs *k*:

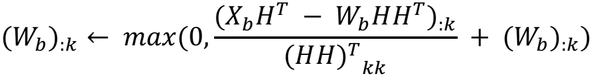

After updating the program usages, we add the batch’s new contributions and update the gene-program matrix using the refreshed global statistics.

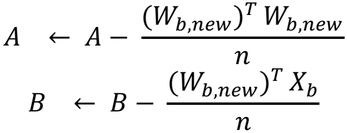

This avoids recomputing the statistics over the entire dataset after every batch. The statistics persist across epochs and are accumulated in double precision to reduce numerical error from repeated subtraction and addition.

Then updates its gene programs, sequentially over programs *k*:

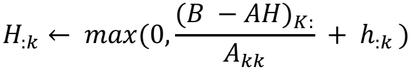

Within each batch, convergence of the factor updates is assessed using the maximum absolute parameter change normalized by the mean of the updated factor. Reconstruction error is evaluated after each epoch. A patience parameter allows epochs without improvement before stopping, and the best recorded factors are restored when necessary. For unregularized factorization, program vectors are also normalized after each epoch, with compensating rescaling of the program usages. This preserves the reconstructed matrix while limiting numerical instability caused by growth in factor magnitudes.

To overlap data preparation, transfer, and computation, a background CPU worker gathers the next batch into one of two alternating pinned-memory buffers. A dedicated GPU copy stream transfers the prepared batch asynchronously, while the main GPU stream performs HALS updates on the current batch. GPU events coordinate buffer reuse and ensure each transfer completes before its batch is processed. This pipeline reduces GPU idle time caused by data preparation and transfer.

## 2 Evaluation

### 2.1 Measure reconstruction error

Reconstruction error quantifies how far the inferred program usage (W) and gene program (H) matrices recapitulate the original expression matrix (X). We compute this using the Frobenius norm of the residual, which sums the squared deviations across all gene-by-cell entries.

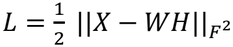

### 2.2 Accessing stability among NMF replicates

Because NMF is a non-convex optimization problem, different initializations can converge to different local minima, yielding variable gene programs across replicates. To quantify the consistency of programs recovered across initializations, we use the silhouette score, which measures how tightly replicate programs cluster together relative to programs from other components. Higher silhouette scores indicate that a given program is reliably recovered across independent runs, while low or negative scores flag unstable components that may reflect initialization artifacts rather than robust biological signals.

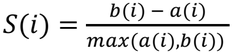

### 2.3 Computing variance explained per gene program

To quantify the contribution of each program to the overall expression variance, we computed per-program variance explained following the procedure described in Schnitzler & Kang et al. (2024). Briefly, for each program *k*, we calculate the reduction in total reconstruction error attributable to that program and normalized by the total variance of X. This provides a relative ranking of programs by the amount of transcriptional variance each captures.

First, we projected *X* onto the direction of the *k*-th program vector h_k (the *k*-th row of the gene program matrix *H*) to obtain a program’s per-cell usage coefficient:

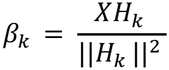

We then formed a rank-1 reconstruction of the cell-by-gene matrix using program *k* alone:

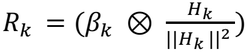

Finally, variance explained by program *k* was computed as the relative reduction in residual variance when *R_k* is subtracted from *X*:

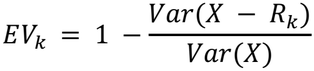

### 2.4 Gene-set and gene ontology (GO) enrichment per program

For each program, we tested the top 300 program genes for enrichment against curated gene-set libraries using a one-sided Fisher’s exact test. The background set for each test comprised the union of all genes in the library excluding the gene-set under evaluation, ensuring that enrichment was assessed relative to the library’s gene universe rather than the full transcriptome. We queried two libraries accessed through the Enrichr catalogue via gseapy: Reactome 2022 for pathway enrichment and GO Biological Process 2023 for GO enrichment. Within each program, p-values across all gene-sets were adjusted for multiple testing using the Benjamini-Hochberg procedure to control the false discovery rate (FDR), and gene-sets were considered significantly enriched at FDR < 0.05.

### 2.5 Transcription factor (TF) motif enrichment per program

To identify TF motifs associated with each gene program’s top 300 genes, we tested for enrichment of motif hits from two approaches. First, we used FIMO to scan promoter and linked enhancer (provided file, in this study, enhancer to gene link is provided by scE2G model, trained with multi-omics data) sequences for matches to motifs from the human MotifCompendium, retaining hits at *p* < 10⁻⁴ in promoters and *p* < 10⁻⁶ in enhancers. We also used Fi-NeMo motif instances called from model-derived sequence contribution scores. We intersected these instances with the same regulatory regions and grouped them by their matched motif cluster. The FIMO *p*-value thresholds applied only to the FIMO scans. We defined promoters as the region from 250 bp upstream to 50 bp downstream of the transcription start site in the direction of transcription and summed enhancer hits across all enhancers linked to each gene.

For each program, we ranked genes by their gene spectra scores and selected the top 300. For each motif source and regulatory element type, the test universe comprised genes in the score matrix with at least one retained hit to any motif. We compared the top-ranked genes in this universe with the remaining genes using a two-sided Welch *t*-test on per-gene hit counts for each motif cluster, following the approach of the previous study^12^. Genes in the universe with zero hits to the cluster being tested contributed a count of zero.

We calculated fold enrichment as the mean hit count in the program gene set divided by the mean count in the background. We adjusted *p*-values using the Benjamini–Hochberg procedure across all program–motif cluster pairs within each combination of motif source and regulatory element type. We considered a motif cluster significantly enriched at FDR < 0.05 and fold enrichment > 1.

### 2.6 Identification of gene program regulators

To identify regulators whose perturbation significantly alters program usage, we implemented three statistical methods suited to different experimental designs. We paired each method with a calibration test to assess the reliability of the statistical inference. For experiments with multiple conditions, we grouped cells by condition and ran the tests independently within each condition to identify which regulator perturbations affected program usage in that condition.

#### 2.6.1 with Mann-Whitney U-test

##### Test

We used the denoised cell-by-program usage matrix and the guide assignment matrix to test whether regulator perturbation was associated with changes in program usage. For each regulator–program pair, we extracted the program usage values and used the guide assignments to identify cells carrying at least one guide targeting the regulator. We considered two reference groups: (1) all cells without a guide targeting that regulator or (2) only cells carrying exclusively non-targeting guides. We generally recommend the first option for experiments with high MOI and the second for experiments with low MOI. We applied a U test to compare program usage between the perturbed and reference groups.

##### Calibration

We used non-targeting guides to generate a null distribution of p-values and compared it with the p-values from the regulator–program tests. For each pseudogene, we randomly sampled (n) non-targeting guides with replacement and treated cells carrying any of the sampled guides as the perturbed group. We tested each pseudogene against all programs using the same Mann–Whitney U test and excluded cells assigned to the pseudogene from the reference group. We repeated the sampling until the number of null tests matched the number of regulator–program tests.

We used Q-Q plots to compare the observed p-values from both sets of tests with the expected quantiles of a uniform distribution on a *-log_10_* scale. Well-calibrated null p-values should approximately follow the diagonal. An excess of small p-values in the regulator–program tests would appear as an upward deviation from the diagonal.

#### 2.6.2 with conditional randomized test (CRT)

##### Test

For more complicated experiment design such as screen with high MOI or expecting batch effect due to cell label reading, biological sample, etc., we implemented the conditional randomization test (CRT) that estimates the effect size of individual regulators to program across different conditions with covariates-aware regression.

##### Normalization

Taking the cell usage matrix, CRT first offers two different normalization methods:

1. Simple normalization across all programs within a cell, summing all usage values to 1
2. Centered log-ratio (CLR) transformation or geometric mean with flooring to the cell usage matrix since many program usages can be zero. For cell *i* and program *k*, let u_raw_, *ik* denote the program usage value. After program usage rows are normalized to sum to one, program effects were modeled after a CLR transformation. First, exact zeros in each day-specific usage matrix are replaced by a data-adaptive floor. Let Q+0.01 denote the first percentile computed over strictly positive usage entries for that day. The initial floor is

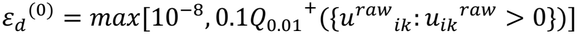

Only exact zero entries are replaced at this stage. The resulting values are row-normalized:

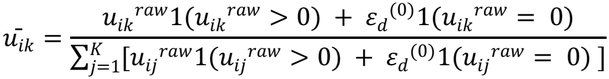

Second, usages apply its internal quantile floor before taking logarithms. In the current implementation, the quantile level is eps_quantile = 10⁻⁴, so

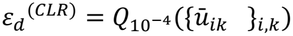

followed by

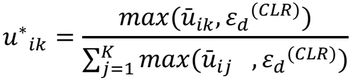

##### The response for program *k* in cell *i* is then

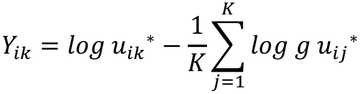

Thus, an estimated perturbation coefficient is interpreted on the CLR scale: it represents a change in the log ratio of one program to the geometric mean of all programs, rather than an absolute change in an unconstrained expression measurement. The realized values of both floors are data dependent and can differ by day. The fixed implementation settings are the 10⁻⁸ lower bound, the 0.1 multiplier applied to the first percentile of positive usages, and the internal 10⁻⁴ usage quantile.

###### Perturbation indicators and covariates

Guide assignments were converted to a binary cell-by-guide matrix A, with A_ij_ = 1 when guide *j* was detected in cell *i*. For target regulator *g*, all guides mapped to that regulator were combined into a union perturbation indicator

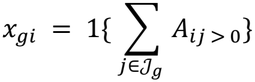

where J_g_ is the set of guides targeting g. A cell was therefore considered treated for target g if at least one guide assigned to g was present; cells carrying multiple guides targeting the same regulator were counted once in the union indicator.

The six-source covariate specification used for the full-day iPSC-EC analysis comprised percent mitochondrial counts (*pct_counts_mt*), biological sample (*biological_sample*), total RNA UMI counts (*total_counts*), guides per cell (*guides_per_cell*), guide UMI counts (*guide_umi_counts*), and the number of genes detected per cell (*n_genes_by_counts*). Count-like variables were transformed as log(1 + x), whereas percent mitochondrial counts were retained on their original scale. The biological sample was represented by indicator variables with one reference level omitted. Constant columns were removed within each day, all retained numeric columns were standardized, and an intercept was included in the model matrix. Consequently, the modeled covariate vector contained

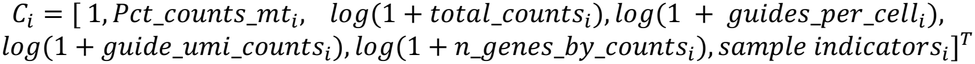

after standardization of the non-intercept columns.

###### Observed effect statistics

For each target g and program k, the observed effect was the ordinary least-squares coefficient of the target union indicator in the covariate-adjusted linear model

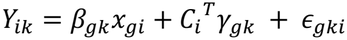

The null hypothesis was the conditional-independence statement

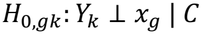

and the test statistic was the absolute value of the estimated target coefficient. Equivalently, define the covariate residual-maker matrix

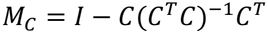

Then the observed coefficient can be written as

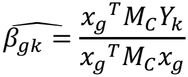

A positive coefficient indicates that the program increased relative to the geometric mean of the remaining programs after covariate adjustment; a negative coefficient indicates a relative decrease.

###### Bernoulli conditional randomization test

For each target regulator, program differential expression estimated the conditional probability of receiving at least one guide for that target, optionally using an L2-regularized logistic regression:

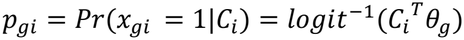

The current implementation uses the lbfgs solver, tolerance of 1e^-6^ and a maximum of 10,000 iterations to ensure convergence. If the model did not converge, the pipeline will flag this with a printed message.

Conditional on the fitted propensity scores, resample rounds, B = 49,999 synthetic perturbation vectors were generated independently under the null:

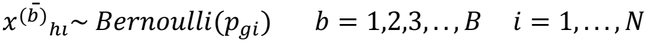

For each synthetic vector, the same covariate-adjusted OLS coefficient was recomputed for every program, yielding a null coefficient for each target-program pair. The empirical two-sided CRT p-value was

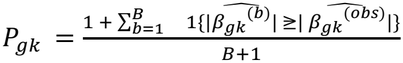

The plus-one correction^99^ gives a valid finite-resampling p-value and prevents zero p-values. With B = 49,999, the minimum attainable empirical p-value is 1/49,999 ≈ 2.0 × 10^−5^. However, the minimal rounds of resample should be at least as many as the total number of perturbations-program pairs ( perturbation x program).

###### Calibration

To validate that CRT produces well-calibrated p-values on our dataset, we performed a pseudogene calibration analysis. We constructed pseudogenes by randomly grouping non-targeting control (NTC) guides into sets of guide numbers, mimicking the experimental design in which each real target gene is perturbed by the same number of guides. For each pseudogene, we then applied the same CRT regression and resampling procedure described above, restricted to cells carrying NTC guides, to compute a null p-value for every program.

###### Efficient Bernoulli resampling with the index sampler

A direct implementation would require an *N × B* binary matrix of Bernoulli draws, which is computationally inefficient. CRT instead uses an exact sparse index sampler. For each cell *i*, the number of null resamples in which the cell is assigned to the treated group is first drawn as

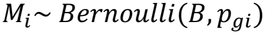

Conditional on M_i_, the sampler chooses M_i_ distinct resample identifiers uniformly without replacement from {1, …, *B*}:

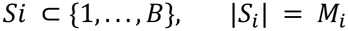

The synthetic treatment is set to one for resamples in *S_i_* and zero otherwise. This procedure is distributionally identical to drawing B independent Bernoulli variables for cell *i*. For any binary pattern *z* with *m* treated resamples,

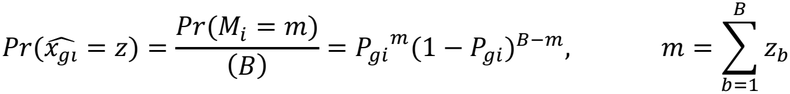

which is exactly the probability of that pattern under *B* independent Bernoulli(*p_g_*_i_) draws. Sampling is independent across cells.

The selected cell indices are stored in a compressed sparse representation. An indptr array identifies the segment corresponding to each resample, and an indices array stores only the cell indices treated in that resample. This avoids storing the dense *N × B* matrix and is particularly efficient when target propensities are small.

The OLS statistic is also evaluated without repeatedly solving a regression. The implementation precomputes

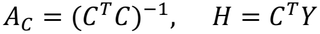

For an observed or resampled treatment vector z, define

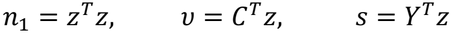

The vector of treatment coefficients across all K programs is then

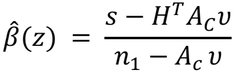

where division is by the scalar denominator. Thus, each null replicate requires sums over the treated cell indices and matrix-vector operations with precomputed quantities, rather than a new least-squares fit for every target-program-resample combination.

###### Construction of frequency-matched NTC pseudo-targets

The NTC calibration curve was constructed from synthetic NTC pseudo-targets. These are computational guide groups rather than biological pseudogenes. Importantly, each NTC pseudo-target was tested over the same full day-specific cell population, using the same CLR outcomes, covariates, propensity-model procedure, Bernoulli sampler, and B = 49,999 resamples as the real targets. The analysis was not restricted to NTC-only cells; cells carrying an NTC guide together with one or more real-targeting guides remained in the common analysis population. Both non-targeting and safe-targeting guides are used and grouped together as NTC guides.

###### Guide frequencies and frequency bins

For guide j, its cell-level frequency was

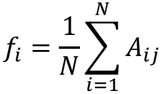

The frequency distribution of real-targeting guides, rather than the NTC guides, was used to define *L* = 10 quantile bins. Let *b(j)* denote the frequency-bin assignment of guide *j*. The same real-guide-derived bin edges were then applied to both real and NTC guides. This makes the bin labels comparable across guide classes and prevents the NTC frequency distribution from defining its own matching scale.

###### Real-target bin signatures

A guide frequency signature was constructed for each real target. Guides for a target were sorted by increasing frequency. For target g with six targeting guides, the signature was

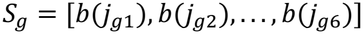

The signature records the multiplicity of guide-frequency bins represented among the six guides. For example, a signature [1, 1, 3, 4, 4, 7] requires two guides from bin 1, one from bin 3, two from bin 4, and one from bin 7. Similar guide frequency signatures were constructed for targets with more than six guides.

###### Frequency-matched NTC group construction

Within each ensemble replicate, NTC guides were shuffled separately within frequency bins. A real-target signature was sampled at random, and an NTC group was formed by taking the required number of currently unused NTC guides from each bin specified by that signature. If the available NTC guides could not satisfy a sampled signature, another signature was attempted. Selected guides were removed from the within-ensemble pools, so an NTC guide was used at most once within a given ensemble. Group construction continued until no additional feasible six-guide groups could be formed; max_groups=None was used, so groups were not deliberately truncated. This procedure was preferred over drawing guides with replacement as this allows all frequency-matched NTC guides to be used.

Ten independently randomized ensemble replicates were generated (n_ensemble = 10) using initial group-construction seed 7, with the ensemble index added to the seed. NTC guides can therefore reappear in different ensemble replicates, but not in multiple pseudo-targets within the same ensemble. The ensemble procedure reduces dependence on any single arbitrary partition of the NTC guide set and samples pseudo-targets across the empirical distribution of real-target frequency signatures.

For NTC group q with guide set Q_q_, the pseudo-target union indicator was

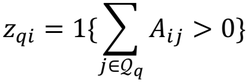

A separate propensity model for the NTC union indicator was fit for each group, followed by the same Bernoulli index-sampler CRT and the same two-sided OLS statistic used for real targets. The base seed for NTC-group CRT resampling was 23, with a group-specific seed derived from the ensemble and group identifiers.

###### NTC pseudo-target QQ calibration curve

For each NTC group, the CRT produced one empirical p-value for each of the *K* programs. P-values were concatenated across all NTC groups, all programs, and all ten ensemble replicates. If the pooled collection contains m p-values and *p_(1)_ ≤ … ≤ p_(m_*_)_ are their ordered values, the expected uniform quantile for rank r is

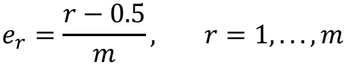

The NTC curve plots

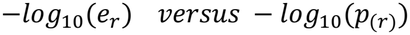

The real-target curve was constructed analogously from all non-NTC target-program p-values, using its own number of points when calculating expected quantiles. Under adequate calibration, the NTC pseudo-target curve should lie near the identity line. Upward deviation indicates an excess of small p-values, whereas downward deviation indicates conservative p-values.

The NTC curve was used as a negative-control calibration diagnostic; it was not used to transform, replace, or otherwise recalibrate the empirical p-values of real targets. Because NTC guides are reused across ensemble replicates and p-values across programs share cells and covariates, the pooled QQ points are correlated. The curve should therefore be interpreted as a descriptive assessment of null behavior rather than as a set of independent observations for a formal goodness-of-fit test.

#### 2.6.3 Matched-cell program differential expression test (“matched programDE”)

##### Test

To infer regulator–program associations, we used propensity score matching followed by covariate-adjusted regression. For each regulator *g*, we compared cells carrying at least one guide targeting *g* with cells carrying other guides. We matched cells separately for each regulator and used the resulting matched sample to test all cNMF programs.

##### Perturbation indicators and propensity score matching

Let *A_ij_* indicate whether guide *j* was detected in cell *i*, and let *J_g_* denote the guides targeting regulator *g*. The treatment indicator was

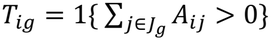

Eligible cells had cNMF usage values, cell metadata, and at least one recorded perturbation assignment. Control cells for regulator (*g*) had *T_ig_* = 0and could carry guides targeting other regulators. We encoded categorical covariates as factors and standardized continuous covariates. For designated count covariates, we added *log_1+x_* terms alongside the original terms. Highly correlated numeric terms were screened using a Pearson correlation threshold of (|*r*|>0.95).

For each regulator, we estimated the probability of treatment by logistic regression,

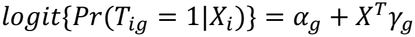

where *X_i_* contains the retained matching covariates. We used MatchIt to select nearest-neighbor controls without replacement based on the absolute difference in fitted propensity scores. A regulator was tested if at least 50 treated cells and 50 control cells remained after matching.

##### Program usage transformation

For regulator *g* and program *k*, let *M_g_* denote the matched cells and *U_ik_* the program usage supplied for cell *i*. We multiplied usages by 10^6^ and set the pseudocount *ψ_gk_* to the fifth percentile of strictly positive scaled usages among cells in *M_g_*. If all matched usages were zero, we set *ψ_gk_* = 1. The response was

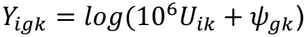

##### Effect estimate and p-value

For each regulator–program pair, we fit the linear model

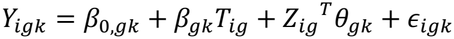

using the matching weights returned by MatchIt. The adjustment vector *Z_ig_* comprised the retained cell covariates and fitted propensity score. The treatment coefficient *β^_gk_* was the estimated association on the log usage scale. Because the model was additive, this coefficient also equals the difference in fitted outcomes obtained by setting treatment to one and zero while holding the adjustment variables fixed.

We tested H_o,gk_ : *β_gk_* = 0 using a sandwich standard error clustered by a matched set. The two-sided p-value was

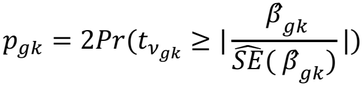

where *ν*_g*k*_ is the residual degrees of freedom of the fitted model.

#### Calibration

To obtain null p-values, we constructed pseudo-targets by randomly drawing six non-targeting control guides per group, with no repeated guide within a group. For pseudo-target *q* with guide set Q_q_, a cell was pseudo-treated if it carried any guide in that group,

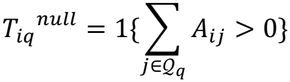

Eligible cells without a guide from Q_q_ formed the candidate control pool. For each pseudo-target, we refit the propensity model, matched pseudo-treated cells to controls, and recomputed the program-specific pseudocounts in the resulting matched sample. We then applied the weighted regression and matched-set-clustered t-test described above. Each eligible pseudo-target yielded one null p-value per program. The pooled pseudo-target–program p-values provided a negative-control distribution for assessing whether the test produced an excess of small p-values relative to the uniform distribution.

## 3 Interpretation

### 3.1 Gene program visualization

For each inferred gene program, we visualized its usage across cells and conditions, its highest-loading genes and enriched GO terms, and its response to genetic perturbations.

| **Panel** | **Quantity displayed** | **Scope** |
|---|---|---|
| Program usage UMAP | Cells colored by their usage of the focal program. | All cells |
| Program usage violin plot | Distribution of per-cell usage of the focal program in each condition. | Across conditions |
| Top-loading genes | Genes ranked by their loading scores in the focal program. | Per program |
| GO enrichment | Top GO terms ranked by adjusted *p*-value and displayed as −log<sub>10</sub>(adjusted *p*-value). | Per program |
| Program usage correlation | Pearson correlations between the focal program and other programs based on their usage across cells. | All cells |
| Regulator effect bar plot | Largest and smallest significant log<sub>2</sub> fold changes in focal program usage across perturbations. | Per condition |
| Regulator effect volcano plot | Log<sub>2</sub> fold change in focal program usage versus −log<sub>10</sub>(adjusted *p*-value), with one point per tested regulator. | Per condition |
| Regulator expression dot plot | RNA expression of regulators selected in the corresponding effect bar plot. Dot color indicates mean expression and dot size indicates the fraction of cells with detectable expression. | Across conditions, with regulators selected per condition |
| Program perturbation correlation waterfall | Ranked Pearson correlations between the focal program and other programs based on their log<sub>2</sub> fold-change profiles across tested regulators. | Per condition |
| Regulator effect heatmap | Log<sub>2</sub> fold changes for regulators significant in at least one condition. Asterisks mark significant regulator–condition pairs. PDF and SVG reports also show relative mean program usage alongside the heatmap. | Across conditions |

### 3.2 Perturbed-gene visualization

For each perturbed gene, we visualized its expression, guide assignments, and knockdown relative to control cells. We also summarized its gene loadings and the effects of its perturbation on program usage.

| **Panel** | **Quantity displayed** | **Scope** |
|---|---|---|
| Perturbed gene expression UMAP | Cells colored by RNA expression of the targeted gene. | All cells |
| Perturbed gene guide assignment UMAP | Cells colored by their summed guide assignment values for guides targeting the focal gene. | All cells |
| Perturbed gene expression dot plot | Mean target-gene expression and the fraction of cells with detectable expression, indicated by dot color and size, respectively. | Across conditions |
| Top-loading programs | Programs ranked by the targeted gene’s loading score in each program. | Per targeted gene |
| Knockdown versus control | Mean target-gene expression in perturbed and control cells after per-cell normalization to 10,000 counts. Means and standard errors are expressed relative to the corresponding control mean. | Pooled and per condition |
| Gene loading correlation | Pearson correlations between the targeted gene and other genes based on their loading profiles across programs. | Across programs |
| Program effect bar plot | Largest and smallest significant log<sub>2</sub> fold changes in program usage following perturbation of the targeted gene. | Per condition |
| Program effect volcano plot | Log<sub>2</sub> fold change in usage versus −log<sub>10</sub>(adjusted *p*-value), with one point per tested program. | Per condition |
| Affected program usage dot plot | Usage of programs selected in the corresponding effect bar plot. Dot color indicates mean usage and dot size indicates the fraction of cells with positive usage. | Across conditions, with programs selected per condition |
| Perturbation correlation waterfall | Ranked Pearson correlations between the focal perturbation and other perturbations based on their log<sub>2</sub> fold-change profiles across programs. | Per condition |

In both reports, the effect bar plots, volcano plots, perturbation-selected dot plots, waterfall plots, and regulator effect heatmap were generated from perturbation association results where available. The reporting scripts use an adjusted *p*-value cutoff of 0.05 by default.

### 3.2 Summarization spreadsheet

The pipeline uniformly outputs a worksheet containing one row per perturbation target. In the example workbook, EC is the condition label. For experiments with multiple conditions, the condition-specific columns are repeated for each condition.

Workbook overview

| **Worksheet** | **Row represents** | **Contents** |
|---|---|---|
| Summary | One inferred gene program | Top-loading genes, enrichment results, variance explained, program usage, and perturbation effects. |
| Program Loadings | One ranked gene within one program | The 300 highest-loading genes per program in the example workbook, with gene descriptions from MyGene.info. |
| Targets Summary | One perturbation target | Guide assignments, target expression, knockdown efficiency, associated programs, and correlations between perturbation profiles. |

In the example workbook, EC is the condition label. Condition-specific columns are repeated when multiple conditions are included.

Summary worksheet columns

| **Column** | **Definition** |
|---|---|
| program_name | Identifier of the inferred gene program. |
| manual_annotation_label | Field for a manually assigned program label. |
| manual_timepoint | Field for a manually assigned time point or condition. |
| top10_loaded_genes | The 10 genes with the highest gene loading scores in the program, in descending order. |
| Notes | Free-text field for manual notes about the program. |
| Automatic Timepoint | Condition with the highest mean per-cell usage of the program. |
| Total Enriched GO Terms | Number of Gene Ontology (GO) terms for the program with adjusted *p* ≤ 0.05. |
| Significant regulators with positive effect EC | Number of perturbation associations in EC with adjusted *p* ≤ 0.05 and a positive log<sub>2</sub> fold change in program usage. |
| Significant regulators with negative effect EC | Number of perturbation associations in EC with adjusted *p* ≤ 0.05 and a negative log<sub>2</sub> fold change in program usage. |
| sigfdr0.05_targets_sorted_abslog2fcd_EC | Semicolon-separated list of distinct targets associated with the program in EC at adjusted *p* ≤ 0.05. The workbook compiler preserves the order in the input association results. |
| Top 5 specific regulators (FDR<0.1) EC | Up to five targets with the highest perturbation specificity scores for the program in EC, among associations with adjusted *p* < 0.10. |
| Total Enriched Enhancer Motifs | Field reserved for the number of enriched enhancer motifs. The workbook compiler leaves it blank. |
| Total Enriched Promoter Motifs | Field reserved for the number of enriched promoter motifs. The workbook compiler leaves it blank. |
| top30_loaded_genes | The 30 genes with the highest gene loading scores in the program, in descending order. |
| variance_explained | Per-program variance explained, imported from the evaluation results and reported as a fraction. |
| Mean program score EC | Mean per-cell usage of the program across cells in EC. |
| Fra cells above mean program score EC | Fraction of EC cells whose usage of the program is strictly greater than that program’s mean usage in EC. |
| top10_enriched_genesets | Up to 10 gene sets with adjusted *p* < 0.05, ordered by increasing adjusted *p*-value. |
| top10_enriched_go_terms | Up to 10 GO terms with adjusted *p* < 0.05, ordered by increasing adjusted *p*-value. |
| top5_enriched_enhancer_motif_family | Up to 5 enriched motifs in promoter with adjusted *p* < 0.05, ordered by increasing adjusted *p*-value. |
| top5_enriched_promoter_motif_family | Up to 5 enriched motifs in enhancer with adjusted *p* < 0.05, ordered by increasing adjusted *p*-value. |

Program Loadings worksheet columns

| **Column** | **Definition** |
|---|---|
| Unlabeled first column | Sequential, zero-based row index added during Excel export. |
| Program | Identifier of the gene program, corresponding to program_name in the Summary worksheet. |
| Rank | Position of the gene within the program when genes are ordered by decreasing gene loading score. Rank 1 indicates the highest-loading gene. |
| Gene | Gene symbol or identifier at the indicated rank. |
| Annotation | Gene description retrieved from MyGene.info. N/A indicates that a description was unavailable. |

Targets Summary worksheet columns

| **Column** | **Definition** |
|---|---|
| target_name | Gene symbol or control label associated with the perturbation target. |
| mean_expression_EC | Mean RNA expression of the target gene across all EC cells, using the values in the input expression matrix. |
| # Cells EC | Sum of guide assignment values for the target across EC cells, combining assignments with the same target label. |
| significant programs EC | IDs of programs whose usage was associated with perturbation of the target in EC at adjusted *p* < 0.05. |
| # programs EC | Number of programs listed in significant programs EC. |
| top 5 specific programs (FDR < 0.1) EC | Up to five programs with the highest specificity scores for the target in EC, among associations with adjusted *p* < 0.10. |
| top 5 specificity scores (FDR < 0.1) EC | Scores for the programs in the preceding column, in the same order. Specificity is calculated using pointwise mutual information from weights derived from absolute, robustly standardized log<sub>2</sub> fold changes. |
| top 5 pos correls targets (program log2fc) EC | Five other targets with the highest Pearson correlations to the focal target’s log<sub>2</sub> fold-change profile across programs in EC. |
| top 5 pos correls (program log2fc) EC | Pearson correlation coefficients for the targets in the preceding column, in the same order. |
| top 5 neg correls targets (program log2fc) EC | Five other targets with the lowest Pearson correlations to the focal target’s log<sub>2</sub> fold-change profile across programs in EC. |
| top 5 neg correls (program log2fc) EC | Pearson correlation coefficients for the targets in the preceding column, in the same order. |
| kd_efficiency_EC | Percent reduction in mean target-gene expression in perturbed cells relative to control cells in EC, after normalizing each cell to 10,000 counts. Negative values indicate higher expression in perturbed cells. |
| Mean KD efficiency (%) across conditions | Arithmetic mean of the available condition-specific knockdown efficiencies. EC is the only condition in the example, so this equals kd_efficiency_EC. |

### 3.3 LLM-assisted gene program annotation

To annotate gene programs that respond to perturbations in large-scale Perturb-seq datasets, we implemented a LLM-assisted workflow. The workflow uses both the experimental context (cell line, experimental design, and conditions) and PerturbNMF outputs (highest-loading genes, enriched GO terms, and candidate regulators) to query relevant databases and publications. A separate step extracts evidence relevant to the program and its experimental context. The workflow then uses that evidence to propose a label that captures the program’s biological activity and assesses whether the highest-loading genes support the proposed label.

To start off, a separate large language model agent annotated each gene program by following a fixed plan with seven steps in the sandbox. The agent (1) **preparation of program evidence from PerturbNMF results**, (2) **screened for potential confounders**, (3) **searched databases and the literature**, (4) using **evidence retrieved** to propose a program label, (5) optionally **assessed driver genes and ran a validation loop** using either Claude Sonnet (the lower-cost option) or PaperQA2 ^38,39,64^, (6) **program label disambiguation**, and (7) **screen-wide synthesis** for interactive display. Each program had a dedicated folder containing its input tables, plan file (plan.md), and all outputs. The workflow marked each step complete only after its outputs passed deterministic, host-side checks. After annotation, we synthesized findings across programs and displayed the results in an interactive viewer.

#### Language models

Per-program annotation agent: Anthropic Claude claude-sonnet-5, run through the Claude Agent SDK. Limits per program: 250 turns and a US$2.00 spend cap. Programs were processed two at a time. Cross-program regulator synthesis: claude-sonnet-5 at effort level medium, with a limit of 6,000 output tokens.Screen-wide hypothesis generation: claude-sonnet-5 at effort level high, with a limit of 32,000 output tokens, in a single call. No sampling temperature was set for the Claude calls. Structured outputs were requested and parsed against fixed Pydantic schemas. If used: an optional driver-gene assessment used paper-qa with OpenAI gpt-4o (answer and summary model) and text-embedding-3-small embeddings, at temperature 0 with 10 evidence passages per question. Otherwise, driver genes were judged by the annotation agent from the papers it had read. If regulator synthesis was run with the session backend rather than the API, state the model of the Claude Code session that answered, because the run records log it only as “claude-code-session”.

#### Prompts

The agent received a one-line task: annotate program *k* with the program-annotator skill by working through its plan until every required step is done, and write only inside the program’s folder. Detailed instructions came from a versioned skill (agent/program-annotator-skill): a top-level description of the steps and rules, plus one reference file per task (literature, label, driver genes, interpretation) and the output schemas.

The instructions set the following rules:

- Evidence may come only from the program’s files and from papers the agent actually read; nothing from the model’s prior knowledge counts as evidence.
- Every claim must name the genes, regulators or terms that support it and the evidence identifiers it rests on. A claim with fewer than two supporting items must be labelled as speculation.
- Citations must be selected from a reference pool of read papers, never recalled.
- Mechanisms must agree with the sign of each knockdown effect.
- Confounders must be considered before biological explanations.

The prompts for the cross-program synthesis and hypothesis generation are stored as separate system and task files (prompts/regulator_synthesis/, prompts/hypotheses/). The SHA-256 hash of every prompt used was recorded in each step’s run record. All prompts are available in the code repository.

#### Preparation of program evidence from PerturbNMF results

The workflow retained the 300 highest-loading genes per program by default, along with GO terms and condition-specific regulator–program associations at adjusted p < 0.05. We calculated a gene distinctiveness score that downweighted genes appearing among the highest-loading genes in many programs.

For each program, the agent was given the following inputs:

1. program metadata: cell type, conditions and per-condition usage;
2. the top 300 genes, ranked by loading, with a distinctiveness score marking genes high in this program and low in others;
3. every significant CRISPRi knockdown effect on program activity (regulator, condition, log2 fold change, adjusted *P*), where a negative log2FC means the regulator activates the program;
4. significant GO terms;
5. STRING functional enrichment, protein–protein interaction (PPI) enrichment and the STRING links among the program’s regulators.

#### Screened for potential confounders

Before annotation, we screened the 50 highest-loading genes of each program. The background was the union of the top 300 genes from every program. We used one-sided hypergeometric tests to assess overrepresentation of gene families and marker sets, including S and G2/M cell cycle, heat shock, integrated stress response, unfolded protein response, and interferon. The default criteria required at least three overlapping genes and p ≤ 0.001. To assess positional effects, we used genome annotations to compare the number of top-loading genes on the most represented chromosome with the background expectation using a one-sided binomial test. We flagged chromosomes with at least twofold enrichment and p ≤ 0.001 and recorded the 10 Mb window containing the most top-loading genes. We also recorded which top-loading genes were themselves perturbation targets. The agent used these results to assess whether a confounding factor primarily explained the program, contributed to it, was ruled out, or could not be assessed.

#### Database and literature search

For each program, the workflow retrieved gene identifiers, aliases, and functional descriptions for the highest-loading genes and candidate regulators from MyGene.info, NCBI Gene, and UniProt. It used STRING v12.0 to identify enriched functional terms and queried OmniPath for curated interactions between candidate regulators and their target genes.

The literature search ran through the Claude SDK and used the experimental context, including the cell line, experimental design, and conditions, to guide queries. The search began with PubMed and literature linked to NCBI Gene records, then drew on supplementary sources as needed. The workflow located open-access full text and downloaded available PDFs to local storage. With Claude or PaperQA2^38,39,64^ retrieved relevant passages from the collected papers and generated cited answers about gene function. A Claude agent synthesized those answers alongside the program evidence to propose a short label and a one-sentence functional description.

| **Resource** | **Role in annotation** |
|---|---|
| PubMed and NCBI GeneRIF | Identified papers on gene function and regulator–process relationships. GeneRIF supplied gene-linked papers when initial searches yielded few relevant results. |
| OpenAlex, Crossref, Nature, and arXiv | Supplementary sources available to broaden literature searches. |
| PubMed Central and Unpaywall | Located open-access full text. |
| PaperQA2 | Retrieved passages from collected papers and generated cited answers for label synthesis and driver-gene assessment. |
| MyGene.info, NCBI Gene, and UniProt | Supplied gene identifiers, aliases, and functional descriptions. |
| Gene Ontology, STRING v12.0, and OmniPath | Supplied functional terms, protein associations, and curated regulator–gene interactions. |

#### Evidence retrieval

The agent retrieved evidence through tool scripts (”skills”). Each script took one JSON request and appended its results directly to the program’s files. The sources were:

- Gene annotation: MyGene.info, NCBI Gene (E-utilities) and reviewed UniProtKB/Swiss-Prot entries, for the top 20 program genes and every significant regulator.
- Regulator–gene interactions: OmniPath, querying every regulator × top-gene pair in both directions. The datasets covered were curated signalling, kinase–substrate, ligand–receptor, CollecTRI, DoRothEA and TF–target, miRNA and lncRNA interactions. Both found and not-found pairs were recorded.
- Enrichment and PPI: STRING v12.0 (*Homo sapiens*, taxid 9606; combined score ≥ 700).
- Literature search: PubMed (E-utilities), NCBI GeneRIF, OpenAlex, Crossref (including Nature-portfolio journals), and arXiv. Each gene’s own function papers were ranked by gene in title, then matched to the screen’s cell type, then primary research over reviews.
- Full text: open-access PDFs, retrieved in order from publisher links, the PMC Open Access data set, PMID-to-PMCID conversion, and Unpaywall. The agent read the first [three] pages of each paper (up to ten).
- Background only: Wikipedia was available for background and was never cited.

For each paper it read, the agent recorded a one- or two-sentence finding (with assay and system), a stance toward the program’s theme (supports, contradicts, mixed, or context only), and the species or cell type. Off-topic hits were marked irrelevant. The target was 8–15 read papers per program, covering the strongest regulators and the top genes. [The agent also had general web search and fetch tools. Retrieval outside the skills is recorded only in the agent transcripts.]

A deterministic script (build_regulator_context.py) then summarized, for each regulator:

- its function;
- its curated interactions with the program’s genes;
- its specificity across programs, i.e. the number of other programs it significantly moves;
- its STRING links to the other regulators, typed as experimental, curated or predicted.

Using the evidence retrieved and database information, the agent generates an initial label for the program.

#### Functional modules within programs

The agent identified up to five subsets of genes within a program that shared a narrower biological function or mechanism than the overall program label. For each module, it recorded the member genes, a brief mechanistic description, the supporting evidence, and a rating of supported, suggestive, or speculative. A supported module required evidence from several member genes and a relevant functional term. The agent also rated the coherence of the whole program, allowing a program to contain several distinct processes.

#### Validation of model outputs

Model outputs were checked automatically at three levels.

1. Step gating. No step could be marked complete until its outputs passed the following checks (validate_program.py). On a failure, the agent received the error and had to correct its outputs.

- Gene information: present for every required gene.
- Interactions: every regulator tested.
- Literature: at least one read paper, and every read paper has a finding and a valid stance.
- Label: within the length limit, and names at least one gene of the program.
- Driver genes: every cited PMID is a read paper.
- Interpretation: all eight confounders are assessed with valid statuses. Every gene, regulator, PMID and evidence identifier named is in the program’s evidence allow-lists. Every filled slot cites at least one evidence identifier. The interpretation was built for the current label. Completed steps were rechecked after the run, and any step that no longer passed was reopened together with the steps built on it.
2. Synthesis filters. Finding identifiers not present in the run were removed from the synthesis outputs. A regulator claim left resting on fewer than two programs was discarded. A hypothesis that named a gene not perturbed in the screen, or that was left without a supporting finding, was discarded. All removals were logged.
3. Isolation. Each agent ran in a Bubblewrap sandbox in which only its own program folder was writable and other programs’ outputs and API credentials were not visible. A canary test verified this isolation before any model call, and a program was skipped if the test failed.

Every step wrote a run record containing the model, prompt hashes, output hashes, duration, cost and check results. The full agent transcripts were retained. For example, PerturbNMF(GPU, 2026) P38 label should be partial EMT instead of EMT as the agent suggested.

#### Program label disambiguation

After initial labels were assigned independently, a screen-wide pass compared labels in pairs. It grouped programs when their normalized family names matched or one contained the other, or when their full labels had a word-token Jaccard similarity of at least 0.60. For each group, a Claude agent reviewed the existing labels, functional descriptions, and top-loading and distinctive genes. Where programs shared a biological family, it standardized the family name and used a gene-supported process, compartment, phase, or cell state to distinguish individual programs. For example, two cell-cycle programs could be labeled *Cell cycle – G1/S* and *Cell cycle – G2/M*. The workflow preserved the original names for traceability and flagged labels that remained similar after this pass.

#### Screen-wide synthesis

The final interpretation linked claims to numbered evidence records and described the upstream trigger, the mechanism that could explain coordinated expression, and the resulting cellular response where supported. The synthesis stage compared interpretations for regulators implicated across programs and generated ranked hypotheses with proposed experiments. An HTML viewer presented the program annotations and screen-wide hypotheses.

### 3.4 Kosmos AI scientist assisted hypothesis generation

Kosmos (Edison Scientific) is an AI scientist that performs data analyses and scientific literature searches and reasons across the resulting findings^41^. We used Kosmos (accessed November 2026) in a two-stage workflow to generate and prioritize testable biological hypotheses from the teloHAEC CRISPRi Perturb-seq screen.

For the discovery stage (Prompt 1), we launched three runs in separate project contexts using identical prompts and input data. All three received the same PerturbNMF pipeline outputs, including perturbation-program associations, gene loadings, and program annotations. And also, three supporting documents: i) “STUDY_CONTEXT.md” describing the experimental system and study design, ii) “DATA_GUIDE.md” explaining the input files and how interpret these, and iii) “RULES.md” specifying how evidence should be evaluated and the output format.

In Prompt 1 we instructed Kosmos to review all significant regulator-program associations while retaining the supplied statistics and significance thresholds. We asked it to develop testable biological explanations using the genes contributing to each program. We explicitly required Kosmos to separately assess each regulator-program pair and not to assume that effects involving the same regulator or program shared a mechanism. We required hypotheses to draw on published experiments and distinguish established findings from untested explanations. We asked Kosmos to consider supporting and opposing experimental evidence. We also requested analyses of public datasets where these could help test an explanation. However, we specified that hypotheses should remain eligible when no suitable public dataset was available. Each run independently determined which literature searches to perform and which public datasets to access and analyze. Within each discovery stage run, two assessor subagents reviewed the same evidence to assess whether hypotheses met these requirements and to identify remaining gaps. We asked each run to nominate a provisional main set of 20-30 hypotheses and retain all additional eligible hypotheses without final ranks. Each hypothesis was presented as a short biological argument with a proposed follow-up experiment. The accompanying structured outputs retained the detailed evidence, alternative explanations, and confidence assessments, along with searches, source references, and public-data analyses.

For the comparison stage (Prompt 2), we supplied the hypothesis tables, biological arguments, evidence records, public-data analysis records and references from all three discovery runs in a new project context. We instructed Kosmos to consider regulator-program associations accepted as hypotheses in at least two runs and nominated to a provisional main set in at least one run. This gave 50 hypotheses for comparison. We required the supplied screen statistics and program definitions to be retained. We instructed Kosmos to use two reviewer subagents to assess these hypotheses.

We used a separate agent to prepare summaries alongside these original run files so that the subagent reviewers could assess the hypotheses using a common set of evidence, without initially seeing the preferred explanations or reasons for nomination in the discovery runs. We instructed this agent to identify associations meeting these criteria, organize their reported screen statistics and literature evidence, and link the summaries to the original records.

We instructed the two reviewer subagents to separately assess the biological question, prior experimental evidence, potential contribution, and alternative explanations for every hypothesis before proposing selections. We required relevant published experiments to be checked and the resulting evidence to be shared with both reviewers before they nominated hypotheses. We asked Kosmos to compare the proposed selections with the strongest alternatives and prioritize hypotheses by their expected biological contribution, separately from confidence in the explanation. We also requested public-data checks where these could inform the comparison.

Finally, we asked Kosmos to prioritize ten hypotheses. The final ranking placed four hypotheses in the highest-priority group and fifteen in the next group. All 19 were retained to include the full tie at the selection cutoff. We required Kosmos to present each selected hypothesis as a biological argument describing the supporting and opposing evidence, proposed contribution, confidence and a first follow-up experiment. We also required it to retain the remaining eligible hypotheses and their evidence in the accompanying outputs.

The exact prompts and supporting instructions are provided in https://github.com/EngreitzLab/PerturbNMF-paper.

### Single-cell RNA+ATAC-seq (10x Multiome) data generation and analysis

#### TeloHAEC data analysis

The cNMF software has been updated since the 2024 study, so we downloaded the processed CAD Perturb-seq dataset (214,449 cells × 17,472 genes) and reran the analysis with two approaches.

1. 2026 CPU rerun. We reran cNMF on CPU with the same setup as the 2024 study, using the PerturbNMF sk-cNMF backend. The one change was the iteration cap: we raised it from 1,000 to 3,000 so each factorization could converge. Settings: K = 60, all 17,472 genes as input features, Frobenius loss, coordinate-descent solver (algo = cd), random initialization, tolerance 1×10⁻⁴, and 100 factorization replicates. To get through the longer runs, we split the 100 replicates into 10 parallel jobs of 10, each with a fixed seed list drawn from master seed 14. We then merged the jobs and built the consensus and refit as a single run of 100 replicates.
2. 2026 GPU rerun. We ran PerturbNMF’s torch-cNMF backend on GPU with the same core settings: K = 60, all 17,472 genes, 100 replicates, random initialization, Frobenius loss, seed 14. It used the full-batch HALS solver (algo = halsvar, mode = batch, all 214,449 cells per batch) in double precision. Convergence was tolerance 1×10⁻⁸ with at most 1,000 epochs, and the inner HALS updates ran for at most 1,000 iterations at tolerance 5×10⁻³. Neither run used regularization (α = 0, L1 ratio = 0).

For both reruns, we built the consensus programs at two density thresholds, 0.2 and 2.0, and used dt = 2.0 for all downstream analyses. Both reruns went through the same PerturbNMF Stage-2 evaluation pipeline as the re-staged 2024 output, so all three sets of results are directly comparable. Finally, we matched the 2024 programs to each rerun (top-300 gene overlap, Hungarian matching; see **Comparing program similarity**) to find the best partner for each of the six CAD programs in the 2026 CPU and GPU results. Together, this gives three datasets: the 2024 run downloaded from IGVF portal, the 2026 CPU rerun, and the 2026 GPU rerun.

### Effect of the number of highly variable genes

To test how the number of highly variable genes (HVGs) affects results, we ran PerturbNMF on the teloHAEC 2kG Perturb-seq data (214,449 cells) using the top 5,000 HVGs, the top 8,000 HVGs, or all 17,472 genes. HVGs were ranked by cNMF’s Fano-factor overdispersion on CPM-normalized counts. All three sets came from the same ranking, so the 5,000-gene set is contained in the 8,000-gene set. All other settings were held fixed: the torch HALS solver in full-batch mode on one 80 GB GPU, tol = 1e−8, at most 1,000 epochs, float32, 10 NMF replicates per run, K = 40 and 60, and three random seeds (0, 14, 42). Using all genes instead of a subset of HVGs improved biological enrichment. Compared with 5,000 HVGs at K = 40 (mean of three seeds, density threshold 0.2), it gave 20.4% more enriched GO terms (1,509 vs 1,253), 20.3% more gene sets (831 vs 690), 21.2% more perturbation regulators (175 vs 145) and 21.9% more promoter motif families (117 vs 96). It also changed which programs were found. We paired programs across runs one-to-one by Hungarian matching and called a pair matched if they shared at least 150 of their top 300 genes (50%) and had a spectra Pearson r ≥ 0.7. By that criterion, 40% of the all-gene programs (24/60) had a match in the 5,000-HVG run and 77% (46/60) had a match in the 8,000-HVG run (K = 60, seed 14, density threshold 2.0).

### Speedbench mark using genome-wide Perturb-seq K562 data

To benchmark speed between two models, we downloaded the genome-wide Perturb-seq (GWPS) K562 data from Replogle et al., 2022^65^, with a total of 1,989,578 cells and 8,248 genes. We kept the top 2,000 overdispersed genes and ran 10 iterations of program infer ence with both PerturbNMF and cNMF at K = 10, 20, 30, 40, 50, 80, 100, 150 and 200, using the same seed (14) and the same per-K seed files for both methods. cNMF (CPU backend) ran on a single CPU core of a Sherlock node, with OMP_NUM_THREADS=1 and 4 cores allocated. It used the solver settings of the original 2023 GWPS cNMF run: coordinate descent, Frobenius loss, random initialization, tol = 1e-4, max_iter = 1,000. PerturbNMF (GPU backend) ran on one NVIDIA H100 80 GB GPU with 4 host BLAS threads. It used the HALS solver in mini-batch dataloader mode, where the count matrix stays in host memory and each batch is copied to the GPU. Settings were 100,000 cells per mini-batch (20 batches per epoch), tol = 1e-7, at most 3,000 epochs, and float32 precision. Wall time includes factorization, consensus refit and annotation. Inference took 26.7 h (K = 10) to 988 h (≈41 days, K = 200) for cNMF, versus 0.97 h to 11.5 h for PerturbNMF. That is a 28× to 108× speedup, largest at K = 150. Summed over all nine K values, cNMF took ≈2,920 CPU-hours (≈122 days) and PerturbNMF took ≈34 GPU-hours (≈86× overall). The two methods reached nearly identical prediction error at every K (within 0.6%), and peak GPU memory stayed below 35 GB.

### Comparing program similarity

Program inference isn’t deterministic. Random initialization and the consensus clustering step mean the same biological program can get a different index in each run, so you can’t compare two sets of programs by index. Instead, we find the best 1:1 pairing between the two sets based on their gene content. First, we take the top 300 genes of each program, ranked by spectra score. Using only the top genes means the comparison rests on the genes that define each program, not on the long tail of genes with small weights. For every pair of programs (i from set A, j from set B), we count the genes their top-300 lists share. This gives an overlap matrix, where entry (i, j) runs from 0 (no shared genes) to 300 (identical gene sets). Next, we pair programs with the Hungarian algorithm (linear sum assignment, scipy.optimize.linear_sum_assignment). It finds the 1:1 assignment that maximizes the total number of shared genes across all pairs. This is better than picking each program’s best match on its own, because that can assign two programs to the same partner. The global assignment guarantees every program in A gets a different partner in B. We then reorder set B’s columns so each matched partner sits on the diagonal of the matrix. Strong, one-to-one agreement between the two sets shows up as a bright diagonal with little signal elsewhere. Splits, merges, or programs missing from one set show up as weak diagonal entries or off-diagonal blocks. We call a matched pair reproduced if it shares at least half of its top genes (≥150 of 300). As a check that doesn’t depend on picking a top-N cutoff, we repeat the same matching on the Pearson correlation of the full spectra across all 17,472 genes (reproduced if r ≥ 0.7). We then check whether the two metrics choose the same partner for each program. (**Table S3**)

### Comparing regulator effect similarity

To check whether two factorizations give the same picture of how each regulator affects the programs, we compare regulator effects at the level of the regulator × program response matrix. First, we build that matrix for each run. We normalize each cell’s program usage to sum to 1, so each value is the fraction of that cell’s expression explained by a program. For each regulator, we take the cells carrying a guide against that target and compute its effect on each program as a log2 fold change:

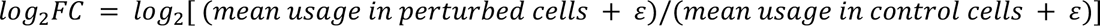

The reference is the pooled negative-control cells, and ε = 10⁻⁹. We keep only regulators with at least 10 perturbed cells. Both runs use the same cells, guide assignments and control set, so their matrices line up row for row. Next, we summarize each regulator’s overall effect by averaging its log2FC across programs. We do this two ways:

1. All programs. We average across all K programs in each run. This needs no program matching, so it compares the two runs’ overall regulator effects.
2. Selected programs. We average across a chosen subset of programs (here, the six CAD-related programs). We pair each selected program in one run with its matched program in the other run, so the two averages cover the same biological programs even though their indices differ.

Finally, we plot each regulator’s average effect in one run against its average in the other, one dot per regulator. Agreement is measured by Pearson and Spearman correlation across regulators. If the two runs agree, the points fall along the y = x line.

### Defining EC-specific programs

To annotate programs as EC-specific, we analysed the degree to which program co-regulated genes were expressed in ECs versus other cell types. We took gene expression TPM data across all available cell types from FANTOM5 and calculated the expression z score of each gene across all cell types. To give each gene an EC specificity score we calculated the average of all z scores for a gene across EC samples. We defined EC specificity scores for each program as the average of the 300 co-regulated genes’ specificity scores and selected 0.19 (90% percentile) as the threshold to call programs as EC-specific (**Table S9**).

### teloHAEC cell culture

The teloHAEC CRISPRi line was cultured as described in Schnitzler et al., 2024 ^15^. Briefly, teloHAEC were grown in Lifeline VascuLife VEGF Endothelial Medium (LL-0003) and expanded for two passages in the absence of doxycycline to avoid CRISPRi induction. We then dissociated and froze teloHAEC in Bambanker cell freezing media (BB05) before 10x Multiome data generation.

### 10x Multiome data generation and processing

Raw FASTQ files, together with a seqspec-derived read-format specification describing barcode, cDNA, and genomic-insert read structure, were processed using the IGVF Consortium uniform processing single-cell pipeline (https://github.com/IGVF/single-cell-pipeline; IGVF Data Portal workflow IGVFWF6403DVII), a Workflow Description Language (WDL) workflow that calls the analysis modules of IGVF atomic-workflows v1.1 in versioned Docker containers and processes ATAC and RNA modalities independently. Reads were processed against GRCh38 with GENCODE v43. ATAC read pairs were aligned with Chromap v0.2.7: adapters were trimmed, cell barcodes were corrected against the ATAC barcode inclusion list (at most one mismatch, posterior probability >= 0.9), alignments with a mapping quality below 30 were discarded, fragments of up to 2,000bp were kept, and PCR duplicates were removed within each barcode. ATAC barcodes were translated to their paired gene-expression barcodes, so that both modalities share cell identifiers, and no Tn5 offset correction was applied at this step. The resulting fragment file was used for pseudobulk peak calling. RNA reads were pseudoaligned and quantified using kallisto|bustools (kb-python v0.29.1) under the “nac” workflow, with an index of mature (spliced) and nascent (unspliced, intron-containing) transcripts built from GRCh38 and GENCODE v43. After barcode correction against the gene expression inclusion list, UMIs were collapsed into counts per gene, and the sum of mature, nascent and ambiguous counts per gene and barcode was used as the count matrix (h5ad), was the input to pseudobulking. The pipeline does not call cells, cells were selected downstream as described below.

### Pseudobulks and per cell QC metrics

Cells were assigned to pseudobulks with the IGVF Consortium pseudobulking pipeline (https://github.com/kundajelab/igvf_pseudobulking_pipeline) using the IGVF Consortium cell annotations (IGVFFI9326YGBL), in which samples multiplexed in two 10x Multiome pools were identified by MULTI-seq (https://www.protocols.io/view/multi-seq-sample-multiplexing-for-10x-genomics-rna-eq2lyw6yqvx9/v1). For each pseudobulk, the ATAC fragments from annotated cells were pooled and retained at their original coordinates in the output fragment file.

For each cell, RNA UMI counts (total transcript counts per barcode) and the number of genes detected (genes with nonzero UMI counts) were computed using Scanpy’s calculate_qc_metrics. The percentage of mitochondrial reads per barcode was calculated as the fraction of a cell’s total UMI counts from genes with GENCODE symbols prefixed “MT-”. ATAC fragment count was defined as the number of unique (deduplicated) fragments assigned to each cell barcode. TSS enrichment was calculated by mapping the two Tn5-shift-corrected insertion sites of each fragment onto a strand-oriented, 4001-bp window (±2000 bp) centered on the nearest transcription start site and taking the ratio of insertion density in the central 11 bp (±5 bp from the TSS) to the mean density in the outermost 100-bp regions at each end of the window (±1901–2000 bp from the TSS). Nucleosomal signal per barcode was calculated as the ratio of Tn5-shift-corrected fragment lengths consistent with mononucleosomal occupancy (148–294 bp) to those consistent with nucleosome-free chromatin (1–147 bp).

### 10x Multiome cell filtering and post-processing

TeloHAEC cells were filtered on six quality control metrics, retaining 15,555 out of 17,139 cells with at least 3,000 RNA UMIs, 1,500 detected genes, and 1,000 ATAC fragments, a TSS enrichment greater than 3, a nucleosome signal ≤ 1.5, and fewer than 30% mitochondrial reads. The Homo sapiens GRCh38 GENCODE 43 transcriptome (https://data.igvf.org/reference-files/IGVFFI9573KOZR/) was used to map gene Ensembl IDs used by the IGVF Consortium’s uniform processing pipeline to the Gene Symbols expected by the scE2G pipeline, summing counts across Ensembl IDs that share a symbol. Data visualization and filtering was performed according to the Generate-Principal-Pseudobulks repository (https://github.com/EngreitzLab/generate-principal-pseudobulks/releases/tag/v1.0.1).

### Predicting which enhancers regulate which genes with scE2G

We used the scE2G model, a logistic regression trained on K562 CRISPRi data^55^, (https://github.com/EngreitzLab/scE2G/releases/tag/v1.3) to predict enhancer–gene regulatory interactions in the filtered teloHAEC single-cell multiome cluster (15,555 cells, ∼395M pseudobulk fragments; **Fig.S7a**). As part of the scE2G pipeline, peaks were called with MACS2 (p < 0.1), and the 150,000 strongest peaks were extended to +/-250bp around their summits and merged if overlapping. Regions overlapping the GRCh38 unified blacklist (https://www.encodeproject.org/files/ENCFF356LFX/) were removed, and GENCODE v43 TSSs (+/- 250bp) were added, giving 157,551 candidate regions of which 157,494 had at least one candidate gene. Genes with a TPM < 1 were excluded from predictions, and the universe was adapted to use GENCODE v43 gene symbols, renaming 909/20,531 genes from RefSeq-style symbols. Using a quantile normalized E2G score cutoff of 0.177, 60,630 E2G links were predicted out of 11,106,687 candidate pairs, involving 44,279 elements and 11,621 genes.

### ChromBPNet data preparation

To train ChomBPNet^52^ v1.0.1 models, we used the same pseudobulk ATAC fragments and the 15,551 candidate regions as for the scE2G predictions (see above and **Data Availability**). Next, we followed the ChromBPNet data preprocessing guidelines (https://github.com/kundajelab/chrombpnet/wiki/Preprocessing), which included removing regions overlapping the ENCODE blacklisted regions extended by 1,057bp on each side yielding 157,503 regions, used five predefined folds for train, test and validation chromosomes, and generated GC-matched background (non-peak) regions for each fold.

### ChromBPNet model training

For each fold, and a range of bias factors (0.5, 0.6, and 0.7), we trained a Tn5 bias model using the background region set, and selected 0.7 as the bias factor. Next, for each fold, we trained a bias-factorized ChromBPNet model with default parameters. On held out test chromosomes, the models reached a Pearson r of 0.69-0.72 (Spearman 0.61-0.65) for peak counts, and a median JSD of 0.35-0.36 for the profile head. Finally, marginal footprinting of the Tn5 motifs gave a maximum response of at most 0.002 in every fold, confirming successful bias correction.

### ChromBPNet-based motif discovery and annotation

Using the counts head of the bias corrected models, we computed DeepSHAP contribution scores and averaged them across the five folds. Next, we ran TF-MoDISco-lite^53^ v2.0.7 with up to 500,000 seqlets per metacluster and 500 bp window. This yielded 51 positive and 4 negative patterns, which were then merged into a non-redundant set of motifs using MotifCompendium v1.0.16 (similarity threshold 0.95), giving 55 motifs as no patterns were merged. Each motif was matched to the human MotifCompendium database with the match score >=0.8, and the motifs were named after the matched TF, or after the motif family when the label listed more than one TF. The seven unmatched motifs kept their cluster ID. Next, we used Fi-NeMo^54^ v0.41 to call motif instances on the fold-averaged contribution scores of the central 1,00bp of the 157,501 regions with a full model input window (2,114bp), using a sparsity penalty *λ*=0.7 and a CWM trim threshold 0.3. We kept the motifs that reproduced the input CWM with a similarity score >=0.8 (all 55 motifs). When hits of the same motif overlapped by more than 3 bp, we replaced that hit with the one with the highest similarity score, resulting in 1,607,806 hits across 55 motifs. The 1,296,234 hits of the 51 positive patterns were used for the downstream analyses.

### Linking motifs to gene programs through scE2G

To test whether TF motifs are enriched in scE2G enhancers of each program’s genes, we followed a previously described strategy^37^. We used the scE2G predictions based on the same multiome data, excluded each gene’s own promoter element (*isSelfPromoter=False* rows were kept), and identified scE2G peaks, with a motif hit fully in it.

For each gene and motif, we computed a score as the sum over hits in the enhancers linked to the gene of the Fi-NeMo^54^ v0.41 global hit coefficient (*hit_coefficient_global*) multiplied by the scE2G score of the link. Genes with a score above 0 were considered carriers of the motif. For each program and motif with at least 10 carriers among the program’s top 300 genes (by loading, K = 60, consensus density threshold 2.0) and at least 10 carriers among all other genes in the cNMF gene spectra (17,472 genes), we compared the scores of the two groups using a one-sided Mann-Whitney U test, and reported 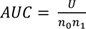 as the effect size, where *n*_0_ and *n*_1_ are the numbers of carriers among the top 300 genes and among the other genes respectively. P-values were adjusted using the Benjamini-Hochberg procedure across all program and motif tests (n=1,512).

## Data Availability

Data is available on the IGVF Data Portal (https://data.igvf.org) at the following accessions:

- Schnitzler&Kang programs

- https://data.igvf.org/analysis-sets/IGVFDS7943IIWZ/ (2024 analysis)
- https://data.igvf.org/analysis-sets/IGVFDS5172IBOB/ (2026 rerun)
- teloHAEC Multiome

- Protocol: https://www.protocols.io/view/multi-seq-for-multiome-igvf-round-2-experiment-1-dfqp3mvn
- Pool 1: https://data.igvf.org/multiplexed-samples/IGVFSM4547BFMA/
- Pool 2: https://data.igvf.org/multiplexed-samples/IGVFSM0539NUPM/
- iPSC-EC

- D0 https://data.igvf.org/analysis-sets/IGVFDS0463XTUH/
- D1 https://data.igvf.org/analysis-sets/IGVFDS0991DBQZ/
- D2 https://data.igvf.org/analysis-sets/IGVFDS4402ZGWJ/
- D3 https://data.igvf.org/analysis-sets/IGVFDS2307REVJ/
- scE2G

- https://data.igvf.org/prediction-sets/IGVFDS4280ZPDO/
- ChromBPNet

- https://data.igvf.org/model-sets/IGVFDS2061LVUZ/
- https://data.igvf.org/prediction-sets/IGVFDS5978ERMP/
- from Replogle et al. 2022^14^:
- Processed genome-wide perturb-seq data on K562 download from:

- https://plus.figshare.com/articles/dataset/_Mapping_information-rich_genotype-phenotype_landscapes_with_genome-scale_Perturb-seq_Replogle_et_al_2022_processed_Perturb-seq_datasets/20029387

## Code Availability

Paper GitHub: https://github.com/EngreitzLab/PerturbNMF-paper

PerturbNMF: https://github.com/EngreitzLab/PerturbNMF

Torch NMF: https://github.com/ymo6/nmf-torch

Torch cNMF: https://github.com/ymo6/torch_based_cNMF

## Acknowledgements

We thank Maggie Chen, Ronghao Zhou, Daniel Li, Sara Geraghty, Mpathi Nzima, Genevieve Roberts, Narges Rezaie, Olivier Poirion, Gary Yang, Ian Whaling, Jennifer Jou, Chong Park, and others members of the IGVF and MorPhiC Consortia for testing the pipeline, assisting with data submission, and providing feedback; Bram Gorissen for discussions on dense NMF; and Eugenio Mattei, Siddarth Wekhande, Seungbyn Baek, Salil Deshpande, Zhewei Shen, and the IGVF Single Cell Focus Group for uniform data processing of 10x Multiome data. We thank Stanford University and the Stanford Research Computing Center for providing computational resources and support as part of the Sherlock High-Performance Compute Cluster. We thank the Stanford Genomics Service Center for sequencing support.

## Funding

This work was supported by the National Institutes of Health (NIH) National Human Genome Research Institute (NHGRI) through the Impact of Genomic Variation on Function (IGVF) Consortium (UM1HG011972 to J.M.E.) and the Molecular Phenotypes of Null Alleles in Cells (MorPhiC) Consortium (U01HG013176 to J.M.E.), and IGVF awards UM1HG012076 (A.T.S.) and U01HG012059 (H.C.); NIH-NHLBI (R01HL164811 to R.M.G. and J.M.E.; P01HL180323 to J.M.E., R.M.G., and K.R.-H.); an Arc Ignite Award from the Arc Institute (J.M.E.); an Impetus Grant supported in part by the Rosenkranz Foundation and the Hevolution Foundation (J.M.E.); the Applebaum Foundation (J.M.E.); and the Novo Nordisk Foundation (NNF21SA0072102 to J.M.E.).

Y.A.M. acknowledges support from the UCSF Quantitative Biosciences Institute (QBI) hackathon mini-grant.

O.P. acknowledges support from the Swiss National Science Foundation (SNSF) through a Postdoc.Mobility fellowship (grant number P500-3_235165).

X.F. was supported by American Heart Association (Award #916258) and the DiGenova Postdoc Seed Grant (Stanford University).

T.C.N. acknowledges support from a fellowship from the American Heart Association and The Children’s Heart Foundation (AHA 917090).

T.Z. acknowledges support from NIH NIGMS (5T32GM007790) and a Predoctoral Fellowship from the American Heart Association (26PRE1565731).

D.A. acknowledges support from American Heart Association / Children’s Heart Foundation Postdoctoral Fellowships (821920 and 23POSTCHF1019753) and a Stanford Maternal and Child Health Research Institute (MCHRI) Postdoctoral Fellowship.

M.U.S. acknowledges support from an NSF Graduate Research Fellowship (DGE-1656518) and the Knight-Hennessy Scholars program at Stanford University.

K.R.-H. is an Investigator of the Howard Hughes Medical Institute.

P.G. is supported by a FutureHouse AI-for-Science Independent Postdoctoral Fellowship; work at FutureHouse is supported by the generosity of Eric and Wendy Schmidt.

## Author Contributions

Y.A.M., O.P., R.G., and J.M.E. designed the study.

Y.A.M. led the development and testing of PerturbNMF.

Y.A.M., R.G., and J.M.E. conceptualized the pipeline.

Y.A.M. and R.G. developed and implemented GPU-accelerated cNMF.

X.F., Y.A.M., and J.M.E. developed the agentic annotation framework.

T.C.N. and Y.A.M. developed and implemented the conditional randomization test.

T.Z. and Y.A.M. developed and implemented the matched program test.

O.P., P.G., and J.M.E. developed and applied agentic methods for hypothesis generation.

Y.A.M., A.K., R.G., O.P., A.E., and J.M.E. developed visualizations.

O.P., X.F., T.Z., T.C.N., A.E., S.H., H.Y.K., and A.K. contributed to testing and improvement of the pipeline.

Y.A.M., O.P., and J.M.E. designed and conducted re-analysis of the teloHAEC Perturb-seq dataset.

H.Y.K., G.R.S., R.M.G., and J.M.E. assessed program annotation.

C.S.M., T.Z., D.A., and O.M.R. generated the 10x Multiome data.

O.P. and J.M.E. conducted ChromBPNet analyses.

K.B., M.U.S., and A.R.G. contributed scE2G predictions.

K.R.-H., A.T.S., S.G.R., R.M.G., and H.C. supervised aspects of the study.

O.P., Y.A.M., and J.M.E. wrote the manuscript with input from all authors.

J.M.E. supervised the study.

## Supplementary Figures

**Figure S1.**
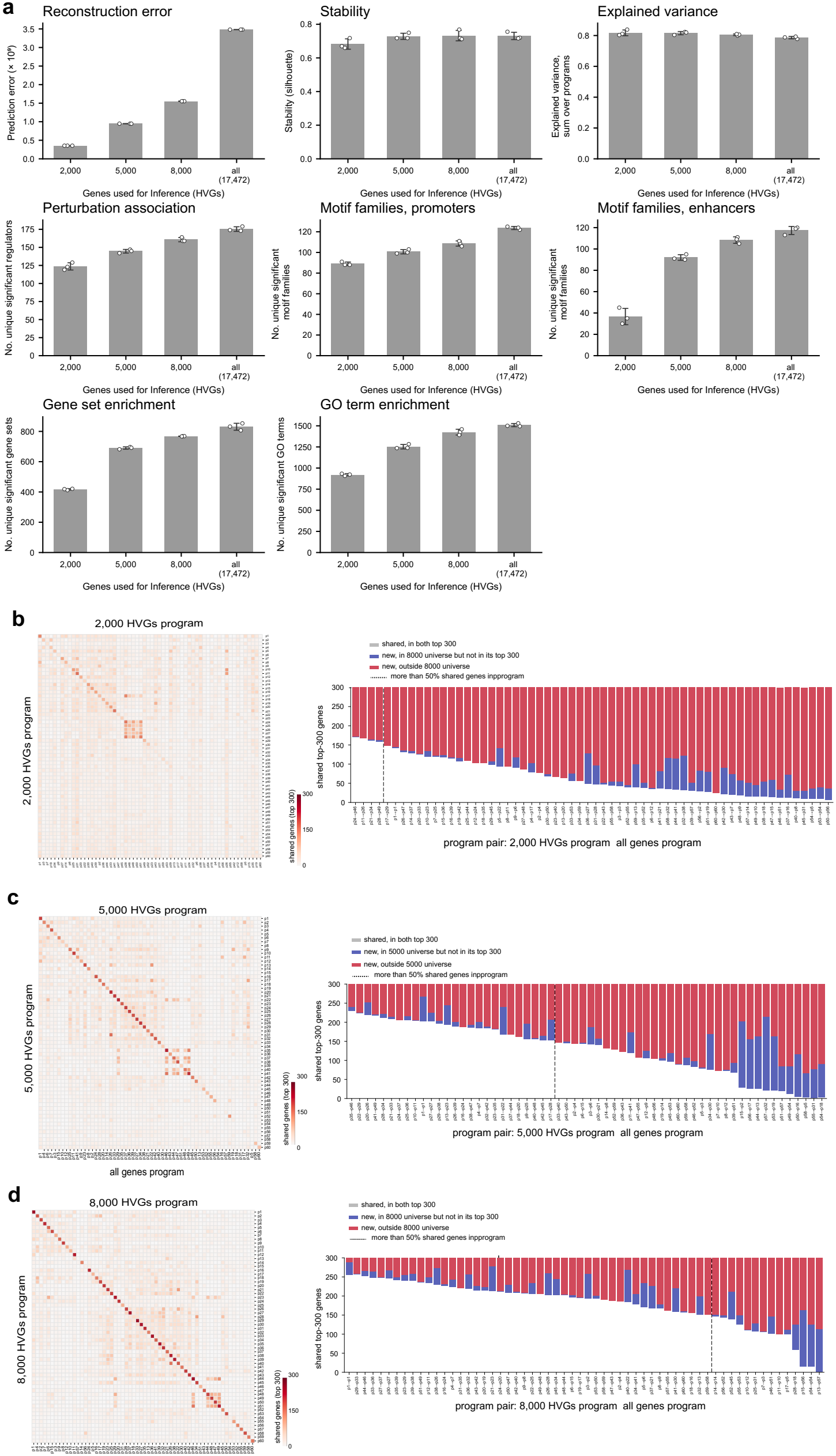
PerturbNMF is able to capture more biological signals with more training genes. **a.** Comparison of PerturbNMF performance on the CAD dataset using 2,000 HVGs, 5,000 HVGs, 8,000 HVGs, or all 17,472 genes at *k* = 40, with random seeds 0, 14, and 42. Values for every metric are listed in order from 2,000 HVGs, 5,000 HVGs to 8,000 HVGs to all 17,472 genes. Reconstruction error increased with input matrix size (3.55 × 10⁸, 9.476 × 10⁸, 1.55 × 10⁹, and 3.48 × 10⁹), while stability (0.682, 0.728, 0.733, and 0.731) and explained variance (0.771, 0.812, 0.786, and 0.775) remained similar. As the number of input genes increased, the analyses identified more enriched motifs at promoter (281, 317, 328, and 373.7) and at enhancer (49, 272, 343, and 379.3), as well as more regulators (127, 146.3, 158.7, and 175.3), enriched gene sets (416.3, 695.7, 763, and 845.3), and GO terms (917.7, 1,260, 1,396.3, and 1,529). These results are consistent with broader recovery of annotated pathways when all genes are retained. **b, c, d.** Comparison of PerturbNMF programs trained using the top 2,000 HVGs (b), 5,000 HVGs (c) or 8,000 HVGs (d) with those trained using all genes at *k* = 60. Left, clustermaps comparing the top 300 genes in each program across training gene sets. Fewer programs are recovered with 2,000 HVGs than with 8,000 HVGs. Right, comparison of the best-matched programs between each HVG set and the all-gene model. More program genes are missing with 2,000 HVGs than with 8,000 HVGs because they fall outside the training gene universe and therefore cannot be identified during model training (For 8000 HVGs, 36 out of 60 programs have less than 50% shared genes; for 5,000 HVGs, 14 out of 60 programs have less than 50% shared genes; for 2,000 HVGs, 4 out of 60 programs have less than 50% shared genes). Gray, genes shared between the top 300 genes of both programs; blue, genes present in the HVG training universe but absent from the HVG program’s top 300 genes; red, genes absent from the HVG training universe. The dashed line, separating program pairs with less than 50% versus at least 50% shared genes.

**Figure S2.**
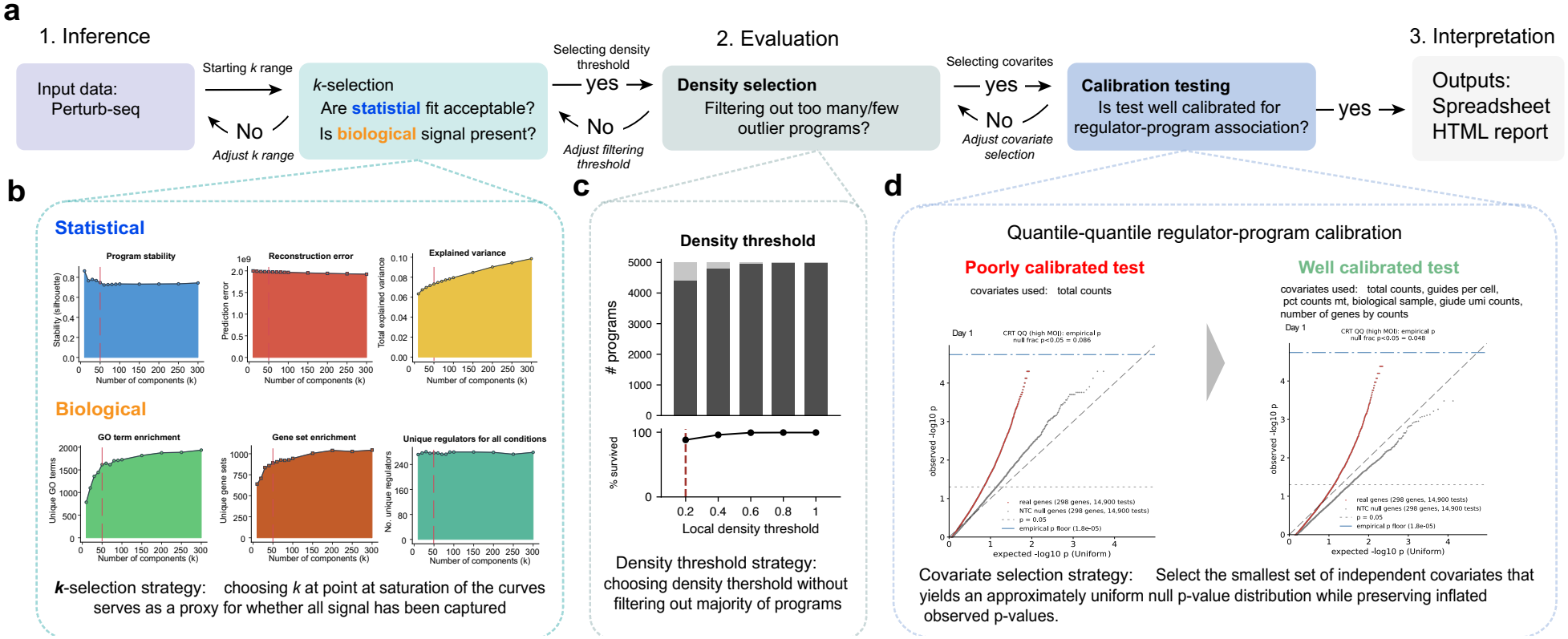
PerturbNMF evaluation framework for gene-program selection and calibration of perturbation-program associations. **a.** Expanded overview of the PerturbNMF evaluation module. The dataset profiles iPSC differentiation into endothelial cells, with 300 selected genes targeted for knockdown on day 0. 121,616 cells with 17,588 genes.Samples were collected daily from day 0 through day 3 and sequenced together using circular-capture Perturb-seq. Given the scRNA-seq count matrix, guide assignments, and a user-defined range of program numbers (K), the pipeline performs cNMF using either a GPU- or CPU-based engine. **b.** The user selects an appropriate K by examining complementary statistical and biological metrics. If these metrics do not meet the desired criteria, the range of K values can be adjusted and reevaluated. In this dataset, K is chosen to be at 50, based on the enrichment and stability curves shown here. **c.** For the selected K, the local-density threshold can then be adjusted to exclude outlier components and determine the final set of programs before proceeding to program interpretation. For this dataset, the density threshold is chosen at 0.2 and 593/5000 outlier programs are filtered before program consensus. **d.** PerturbNMF provides three options for assessing the calibration of perturbation-program associations. Here, the CRT is used with a user-specified set of covariates, which can be revised and retested if calibration is poor. For day 1 samples, adjusting for total counts alone yields a nonuniform null p-value distribution (left). Including additional covariates – guides per cell, percentage of mitochondrial counts, biological sample, UMI counts, and number of detected genes per cell – produces an approximately uniform null p-value distribution, passing the calibration test (right).

**Figure S3.**
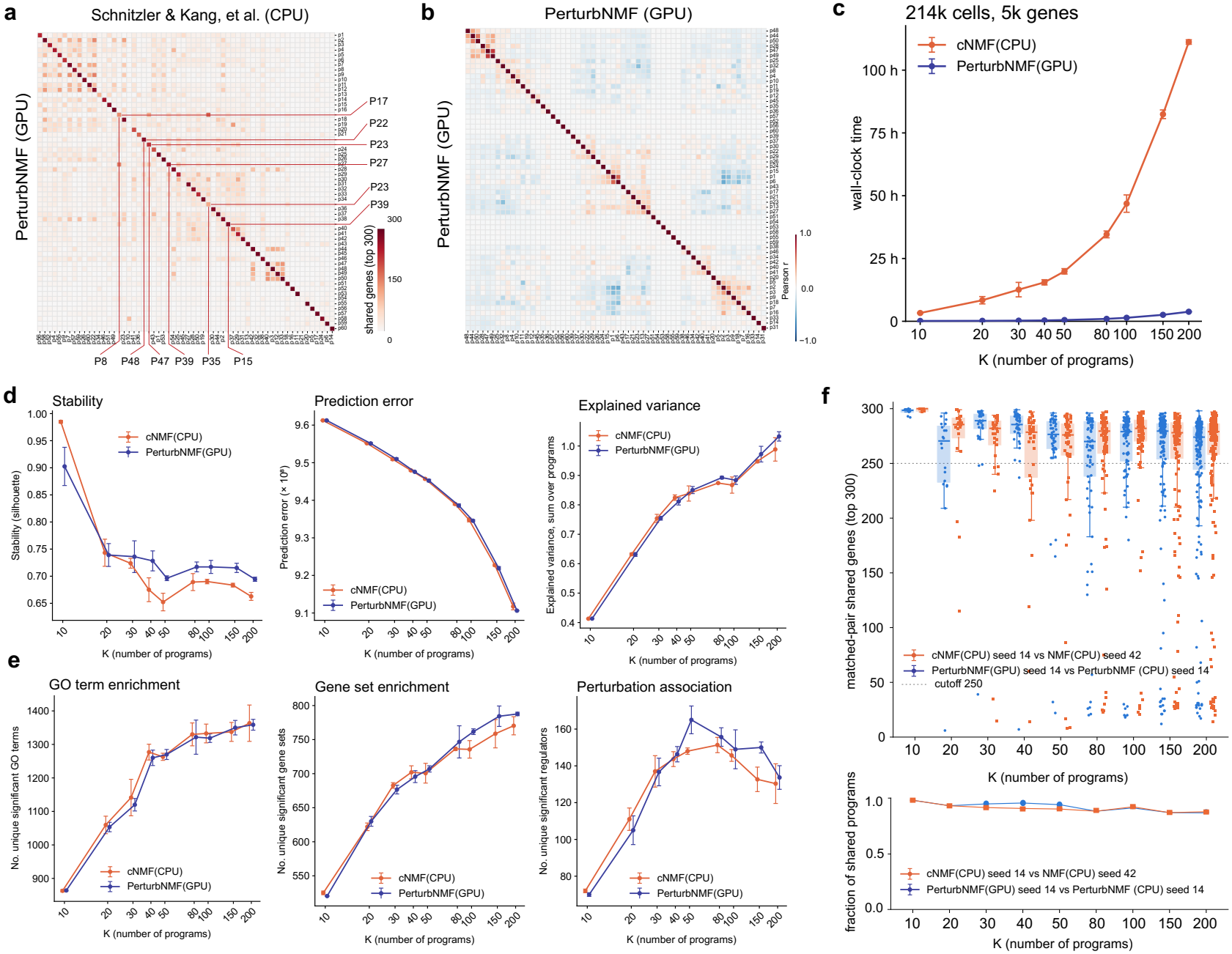
Benchmarking PerturbNMF on the CAD dataset. **a.** Clustermap comparing the top 300 genes per program between PerturbNMF (GPU, 2026) and the previous cNMF(CPU, 2026) analysis downloaded from Nature, using all genes from 214,000 cells. Best-matched programs are positioned along the diagonal, and six CAD-associated programs are highlighted. **b.** Pairwise Pearson correlations between cell-level program activities inferred by GPU-based PerturbNMF at K = 60. Low correlations indicate limited similarity between programs. **c.** Wall-clock runtime comparison between GPU-based PerturbNMF and CPU-based cNMF using 214,449 cells and 5,000 genes at K = 10, 20, 30, 40, 50, 80, 100, 150, and 200. The GPU speed advantage increases with K. **d, e.** Comparison of (**d**) statistical and (**e**) biological evaluation metrics between GPU-based PerturbNMF and CPU-based cNMF across the K values shown in **c**. Both methods achieve similar performance across evaluation categories. **f.** Comparison of CPU- and GPU-based results with variability across random seeds. Top, for 1-on-1 matched programs, the differences between methods are comparable to variability across seeds, indicating highly similar results. Bottom, fraction of the program sharing more than 150 genes is consistently high. Orange, differences between CPU-based cNMF runs with two different seeds; blue, differences between PerturbNMF (GPU) and cNMF (CPU) using the same seed.

**Figure S4.**
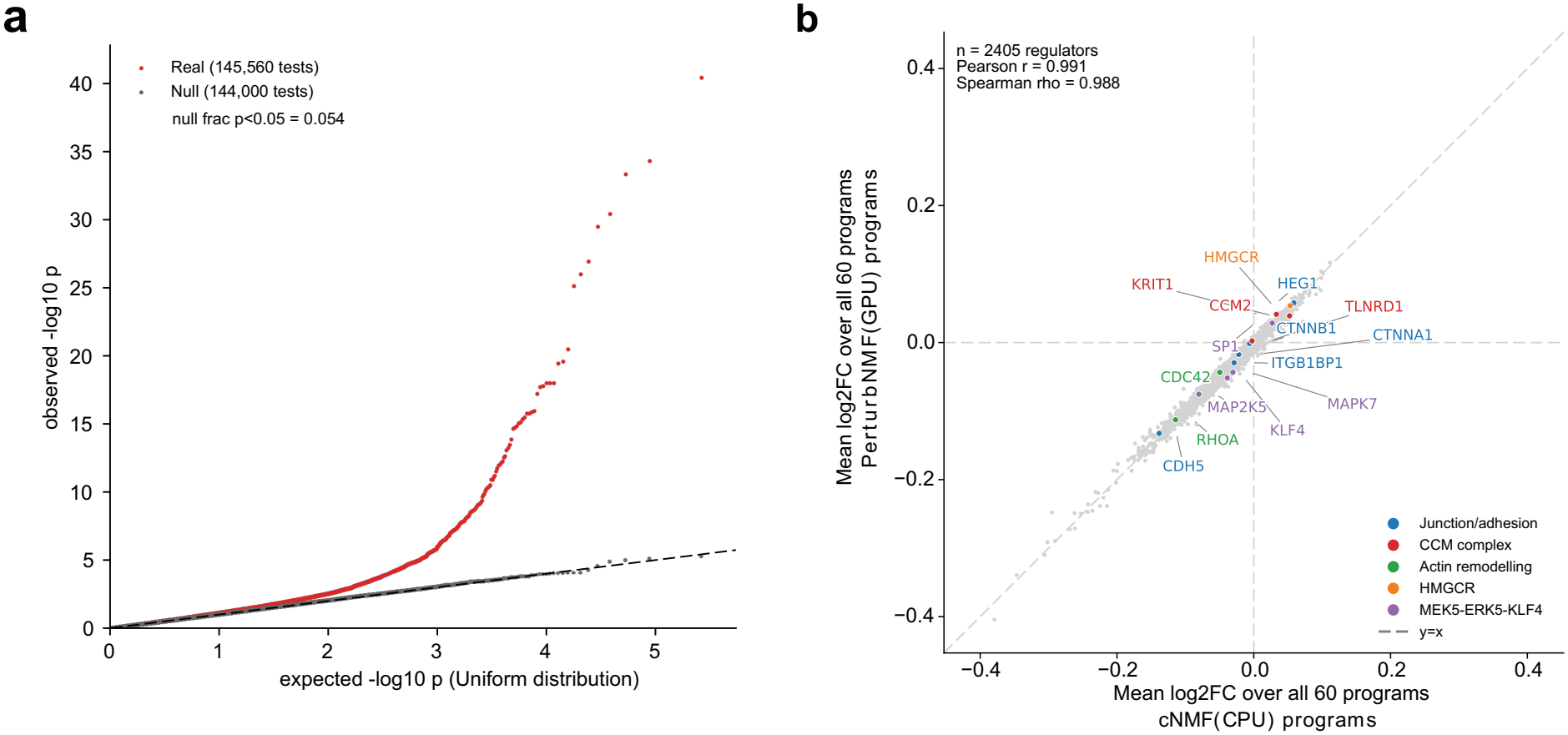
CAD dataset calibration. **a.** Quantile-quantile plot assessing the calibration of the nonparametric U-test on the CAD dataset. Red, observed p-values from 2,426 × 60 which is 145,560 perturbation-program tests are shown. Gray, a total of 144,000 null tests were generated by resampling cells with nontargeting guides, aligning the null distribution. **b.** Comparison of average perturbation effects across 2,405 perturbations and 60 programs between PerturbNMF (GPU, 2026) and cNMF (CPU, 2026) on the CAD dataset, perturbation with less than 10 cells are dropped. Highlighted important regulators at CCM pathway in color. Average effect sizes are highly concordant, with a Pearson correlation of 0.991 and a Spearman correlation of 0.988.

**Figure S5.**
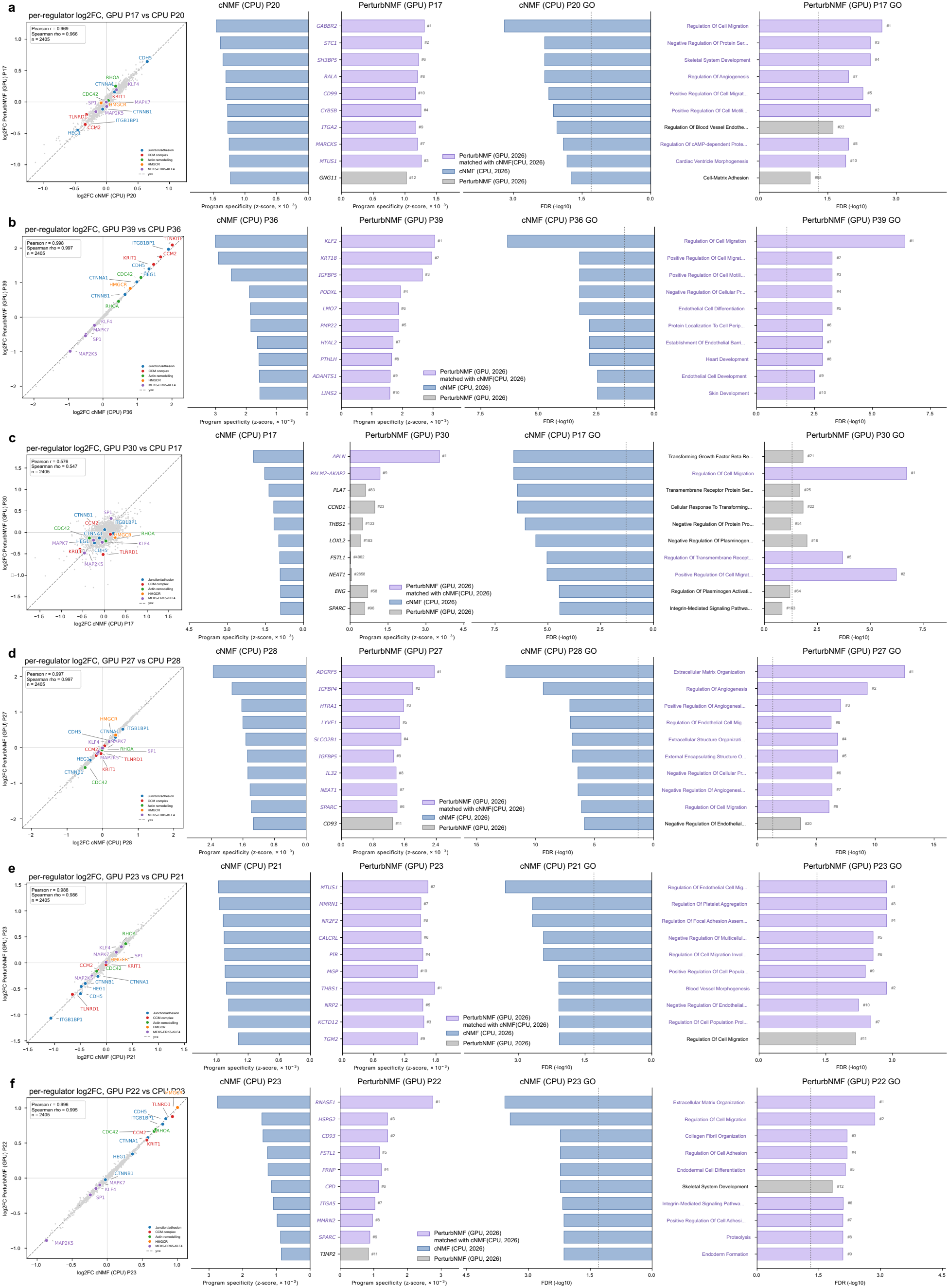
CAD program comparison between GPU and CPU. a-f. Comparison of CPU-based cNMF and GPU-based PerturbNMF across six CAD programs. Left, scatterplots comparing the effects of 2,405 regulators on matched programs, highlighting important CCM pathway regulators in color. Middle, the top 10 genes ranked by loading for cNMF (left) and reordered to align matching names for PerturbNMF (right). Genes shared between both top 10 lists are highlighted in purple and PerturbNMF genes ranks are stated. Right, the top 10 significantly enriched GO terms for cNMF (left) and PerturbNMF (right) reordered to align matching terms. Terms shared between both top 10 lists are highlighted in purple and PerturbNMF GO term ranks are stated.

**Figure S6.**
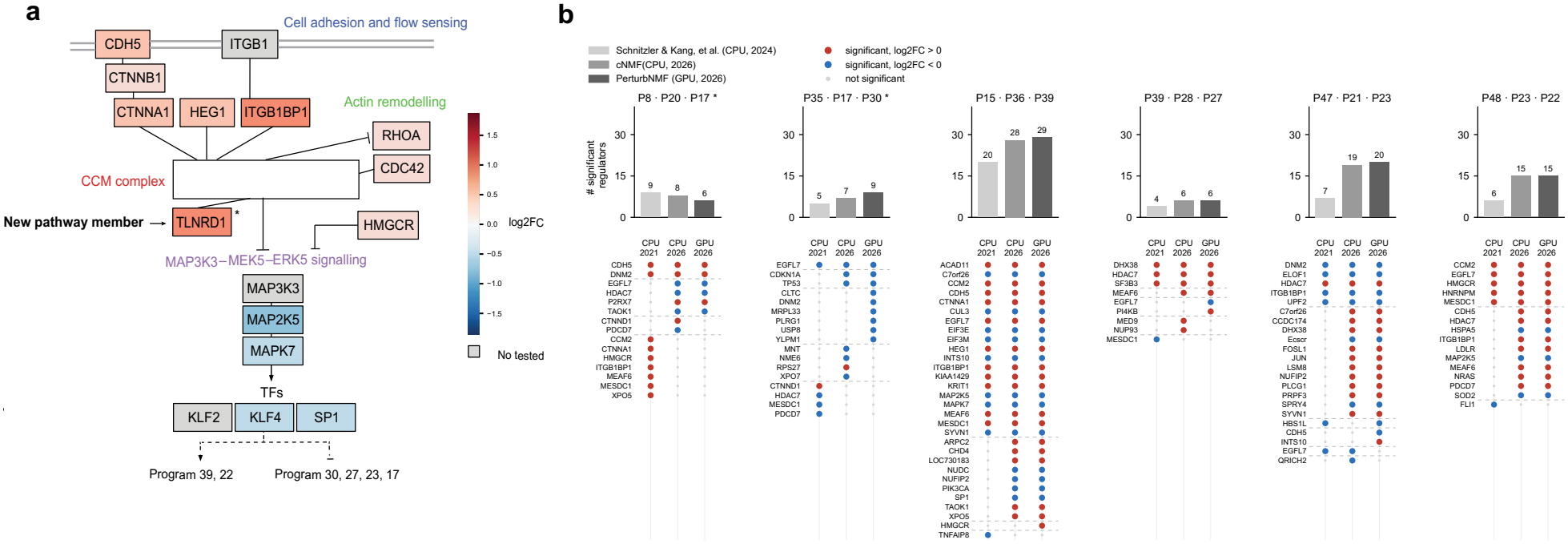
CCM pathway. **a.** Diagram of core CCM regulators and downstream program responses. P39, P22, are upregulated, whereas P30, P27, P23, and P17 are downregulated. **b.** Comparison of regulators associated with the six CAD programs for Schnitzler & Kang et al. (2024), cNMF (CPU, 2026) – a rerun of cNMF (CPU, 2026), and PerturbNMF (GPU, 2026). P8-P20-P17 and P35-P17-P30 are starred as it has weak correlation between the Schnitzler & Kang et al. (2024) and PerturbNMF (GPU, 2026). Regulator names and the direction of their effects are indicated.

**Figure S7.**
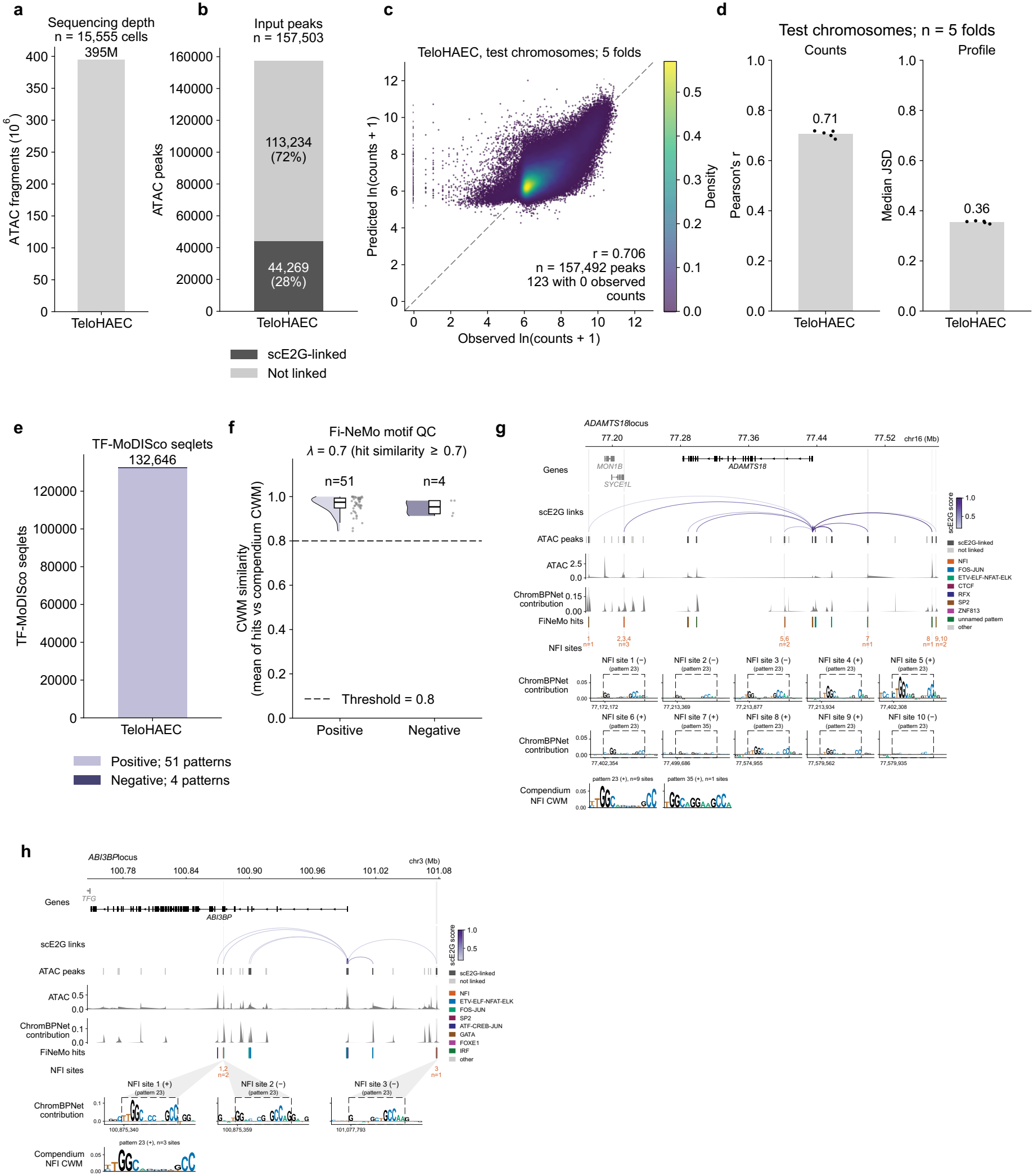
ChromBPNet model of TeloHAEC chromatin accessibility. **a.** Total number of ATAC fragments used to train ChromBPNet model (394.8 million fragments from 15, 555 cells). **b.** Number of ATAC peaks used as ChromBPNet input regions, showing the proportion of scE2G candidate elements (44,269 of 157,503). **c.** Observed vs predicted total Tn5 insertion counts per peak (ln(counts + 1),1000bp) on test chromosomes, pooled across five folds. Color represents point density. **d.** Performance of count (Pearson r between observed and predicted log counts) and profile (median Jensen-Shanon distance (JSD) between observed and predicted profiles) predictions on test chromosomes. Each point shows the performance of an individual fold, the bar height corresponds to the average across five folds. **e.** Number of seqlets mapped with TF-MoDISco from the averages across folds counts head contribution scores. The color shows positive (n=51) and negative (n=4) patterns. **f.** Fi-NeMo motif quality control. For each motif, the cosine similarity between the contribution weight matrix (CWM) averaged over all its hits and its reference CWM in the MotifCompendium. Motifs with CWM similarity below 0.8, indicated with the dashed line, were excluded from downstream analysis. **g.** Locus plot for *ADAMTS18* gene showing from to bottom: genes; scE2G links colored by scE2G score; ATAC peaks; normalized ATAC signal; ChromBPNet contribution scores; TF motif hits identified with Fi-NeMo based on the MotifCompendium database; NFI family TFBSs; zoom-in ChromBPNet contribution scores, and underlying contribution weight matrices (CWMs) for the NFI motif patterns. **h.** Locus plot for *ABI3BP* gene showing from top to bottom: genes; scE2G links colored by scE2G score; ATAC peaks; normalized ATAC signal; ChromBPNet contribution scores; TF motif hits identified with Fi-NeMo based on the MotifCompendium database; NFI family TFBSs; zoom-in ChromBPNet contribution scores, and underlying contribution weight matrices (CWMs) for the NFI motif patterns.

## Supplementary Tables

**Table S1: Table_S1_computational_analysis_summary.xlsx**

Reproducible parameters and performance comparison for computational benchmarking and analysis for Weissman dataset and CAD dataset.

**Table S2: Table_S2_iPSC-EC_CRT_PerturbNMF_output.xlsx**

CRT outputs for real p-value estimation and fake p-value estimation for iPSC to EC differentiation at Day 0 to Day 3.

**Table S3:**

**Table_S3_CAD_cNMF_CPU_2026_vs_PerturbNMF_GPU_2026_program_match.xlsx**

Compare program match between cNMF(CPU, 2026) and PerturbNMF (GPU, 2026)

**Table S4: Table_S4_Summary_report_PerturbNMF_GPU_2026_output.xlsx**

Pipeline summarization output for CAD dataset, PerturbNMF(GPU,2026)

**Table S5: Table_S5_Summary_report_cNMF_CPU_2026_output.xlsx**

Pipeline summarization output for CAD dataset, cNMF(CPU,2026)

**Table S6: Table_S6_program_manual_labels_VS_agent_labels.xlsx**

Comparing manual and agentic programm annotation labels

**Table S7: Table_S7_program38_top300_gene_annotated.xlsx**

Program38 top 300 gene ranking, scores and their annotations

**Table S8: Table_S8_NFI_program38_motif_test.xlsx**

Program38 motif test results

**Table S9: Table_S9_PerturbNMF_GPU_2026_program_EC_specificity.xlsx**

EC specificity score per program

